# Learning-rule-dependent inductive bias of the Drosophila mushroom body connectome: From backpropagation slowdown to multi-timescale dopamine routing

**DOI:** 10.64898/2026.12.09.772337

**Authors:** Samyar Vahabzadeh, Leila Tabrizi, Salar Salehi

## Abstract

Connectome-constrained models often test whether biological wiring outperforms randomized graphs, yet outcomes invert across architectures and plasticity rules. Holding empirical projection-neuron-to-Kenyon-cell (PN→KC) sensory input fixed on one bilateral *Drosophila* mushroom body connectome (FlyWire FAFB v783; 6,235 neurons, 89,769 directed pairs ≥ 5 synapses), we dissected topological inductive bias across four studies.

First, in a preregistered global backpropagation benchmark (GraphSAGE-max, Adam; 1,830 jobs, 30 paired seeds, 60 degree-preserving nulls), the real graph learned more slowly than pooled nulls (median 748.5 vs. 424.0 updates; W^+^=2.0, one-sided p≈ 1, r=-0.9914; slower in 29/30 seeds), reversed sign by layer (16/16 seeds), collapsed under frozen-weight graph swaps, and showed no consistent gain on measured PN recordings.

Second, replacing backpropagation with local three-factor dopamine-gated KC→MBON plasticity inverted the ranking. On dual-valence conditioning (61 topologies × 30 seeds), real FlyWire reached 97.5% ( `tx_23_68` ) and 92.5% ( `assay_6cell` ) versus 15.0% and 55.0% for compartment-scrambled `Null-C` (r=+1.00, p≤ 1.7× 10^-6^, 30/30 seeds), winning 27/27 physiological parameter settings while a fitted 96-MBON decoder hit 100% across all topologies.

Third, coarse valence-block-preserving controls ( `Null-D`, exact 21.58× `PAM/PPL1 × GLUT/AP` odds ratio) matched real single-timescale accuracy, generalized to 100% vs. 0% across three empirical PN datasets (Seki 2017, Badel 2016, Yang 2023), supported zero-forgetting continual learning, and solved reversal saturation under mild homeostatic recovery (λ=0.02: 34.4% to 92.2–96.9%).

Fourth, mechanistic dissection on the identical circuit showed that DAN→MBON implements hardwired feedback alignment (cosθ=+0.266 to +0.684, 30/30 vs. Null-C, p≤ 8.0× 10^-8^) erased by Adam; fine STM/LTM segregation (332,589× PAM; 874,294× PPL1) is required to beat Null-D under uniform-US multi-timescale learning (LTM retention 100% vs. 9.4%/3.1%, p≤ 7.8× 10^-6^); and direct MBON→DAN recurrence drives zero-US second-order conditioning (100% vs. 50.0%, 30/30). Connectome inductive bias is fundamentally learning-rule-dependent.

**Author Summary:** Brain wiring diagrams are often evaluated inside artificial neural networks trained with backpropagation, yet such tests can misjudge what biological circuits actually compute. When we ran a preregistered GraphSAGE benchmark on the adult *Drosophila* mushroom body connectome (FlyWire FAFB v783), the real wiring trained more slowly than degree-matched random graphs. Switching to biologically grounded local three-factor dopamine plasticity on the exact same connectome flipped the result completely: the real wiring decisively beat randomized controls on both synthetic cues and empirical fly olfactory recordings. Dissecting the wiring layer by layer explained why. Coarse opponent dopamine-to-output blocks (21.58× segregation) act as an evolutionarily built-in feedback-alignment matrix that steers local synaptic updates toward the true behavioral gradient—an advantage backpropagation makes redundant. Fine 15-compartment wiring (>332,000× fast/slow separation) is unnecessary for single-timescale learning, but becomes essential when the circuit must protect long-term memory while rapidly reversing short-term memory under uniform reinforcement. Finally, direct feedback from output neurons to dopamine neurons transfers learned value to novel odors without external reinforcement. Whether biological topology helps or hinders thus depends directly on the learning rule.

## 1. Introduction

A persistent question in computational neuroscience is whether the synaptic wiring of biological circuits confers an intrinsic computational advantage beyond cell-class composition, degree distributions, and sensory encoding. The adult *Drosophila melanogaster* mushroom body (MB) offers an exceptional testbed for this question. Whole-brain electron microscopy reconstructions such as FlyWire FAFB v783 map its olfactory projection neurons (PNs), Kenyon cells (KCs), mushroom body output neurons (MBONs), and dopaminergic neurons (DANs) at single-synapse resolution (Dorkenwald et al., 2024; Li et al., 2020), while decades of physiology and behavior have characterized sparse KC population codes, compartment-specific dopamine plasticity, multi-timescale memory storage, and recurrent output-to-dopamine loops (Honegger et al., 2011; Campbell et al., 2013; Barth et al., 2014; Hige et al., 2015; Aso & Rubin, 2016; Aso et al., 2019; Eschbach et al., 2020; Rubin & Aso, 2024).

Previous modeling studies have shown that connectome-versus-random rankings are rarely unconditional. In the larval MB, combining structured and random PN→KC inputs improved discrimination in a specific task regime (Eichler et al., 2017), whereas in the adult MB, nonrandom PN sampling across KC subtypes yielded poorer discrimination than shuffled controls in most tested regimes and reversed depending on which PNs carried task-relevant signals (Zheng et al., 2022). Other studies documented modest dimensionality shifts under spatial shuffling (Li et al., 2020), food-odor categorization concentrated in αβ and partially α′β′ KCs (Chan et al., 2026), and natural-odor restructuring not reducible to glomerular input bias alone (Yang et al., 2023). More recently, Liu (2026) formalized how connectome structure–function rankings can invert depending on unmeasured physiological parameters.

A deeper, largely untested confound is the **learning rule** itself. Graph neural networks (GNNs) such as GraphSAGE (Hamilton et al., 2017) trained with global backpropagation and adaptive optimizers (Adam) have exact access to end-to-end loss gradients across every synapse. In contrast, the biological MB updates KC→MBON synapses locally via three-factor dopamine-gated plasticity (Hige et al., 2015; Jiang & Litwin-Kumar, 2021), without weight transport or global error backpropagation. Under global gradient descent, modular biological topology can hinder rapid cross-network mixing while offering no credit-assignment benefit. Under local three-factor plasticity, however, the fixed DAN→MBON projection matrix must route scalar reinforcement signals to the correct behavioral output channels—effectively solving a hardwired biological feedback-alignment problem (Lillicrap et al., 2016).

To test this hypothesis rigorously without mixing confirmatory and exploratory claims, we carried out a four-part investigation on one frozen bilateral FlyWire FAFB v783 mushroom body graph (6,235 neurons; 89,769 directed pairs at ≥ 5 synapses):

1. **Part I (Preregistered Global Backpropagation Benchmark):** Holding empirical PN→KC sensory input fixed, we tested whether biological message-passing adjacency accelerates supervised GraphSAGE-max learning relative to degree-preserving and sign-stratified rewires, followed by crossed-layer, frozen-weight graph-identity, and empirical PN geometry controls.
2. **Part II (Biophysical Three-Factor Dopamine Plasticity):** Switching to local three-factor plasticity (Jiang & Litwin-Kumar, 2021) on the identical FlyWire substrate, we compared the real connectome against hierarchical null families and single-pathway ablations across four conditioning tasks, two normalizations, three readouts, and a 27-point physiological parameter sweep (Liu, 2026).
3. 2. **Part III (Specialist Controls):** We constructed exact coarse valence-block-preserving nulls ( `Null-D`, `Null-D`_DM ) to separate coarse opponent architecture from fine sub-compartment wiring, tested generalization on three empirical *Drosophila* PN recording panels (Seki et al., 2017; Badel et al., 2016; Yang et al., 2023), evaluated sequential continual learning, and tested whether homeostatic synaptic recovery resolves pure-LTD reversal saturation.
4. **Part IV (Unified Mechanistic Dissection):** On the identical KC–MBON–DAN circuit, we directly contrasted backpropagation against local three-factor plasticity and measured gradient cosine alignment (H1), tested whether fine 15-compartment STM/LTM segregation is required to beat coarse `Null-D` under multi-timescale dual-trace learning (H2), and dissected the causal role of direct MBON→DAN and MBON→MBON recurrence in second-order conditioning and endogenous extinction (H3).

## 2. Results

### 2.1 Part I: Global backpropagation penalizes biological topology in a preregistered GraphSAGE-max benchmark

To isolate downstream topological bias from sensory input changes, we separated the fixed empirical PN→KC sensory matrix S_r_ from the binary message-passing adjacency A^(g)^ in a two-layer GraphSAGE-max network (66,689 parameters) trained with supervised binary cross-entropy (BCE) and Adam on synthetic balanced cue families (Figure 1A–C).

**Figure 1.**
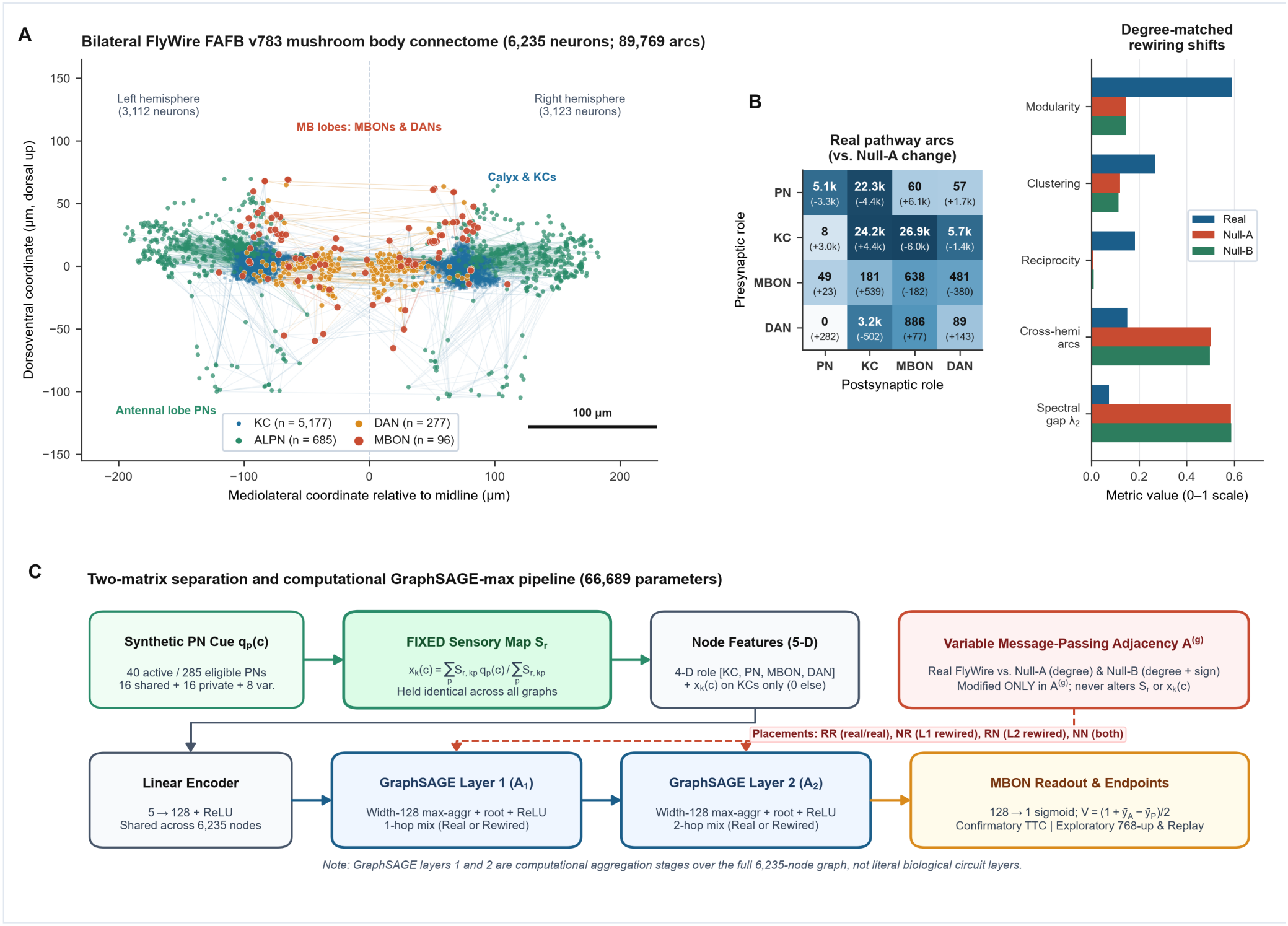
Connectome substrate, structural shifts under rewiring, and two-matrix experimental framework. *(A)* Bilateral spatial projection of all 6,235 modeled neurons in FlyWire FAFB v783 (3,112 left, 3,123 right): 5,177 KCs (steel blue), 685 ALPNs (emerald), 277 DANs (amber), and 96 MBONs (vermilion), overlaid with high-weight synaptic bundles (≥ 15 synapses). (B) Exact 4 × 4 cell-role arc counts in the real connectome with Null-A rewiring changes in parentheses (left), alongside structural metric shifts across the 61 confirmatory graphs (right: modularity, clustering, reciprocity, cross-hemisphere arcs, and largest-component spectral gap λ_2_). (C) Two-matrix separation holding empirical sensory drive S_r_ → x_k_(c) fixed while manipulating downstream adjacency A^(g)^.

In the preregistered confirmatory sweep ( v1.2-prereg-amendment ; 1,830 fresh jobs across 30 paired task/initialization seeds, each pairing one anatomical run with the median of 60 degree-preserving Null-A and transmitter-sign-stratified Null-B rewires), the real FlyWire graph reached the trailing-20 held-out discrimination criterion (≥ 0.75) at a seed-level median of **748.50 updates** (IQR 668.25–838.25), compared with **424.00 updates** (IQR 397.88–448.00) for pooled nulls (Null-A: 410.00; Null-B: 445.75; Figure 2A–B). The preregistered one-sided exact Wilcoxon signed-rank test for faster anatomical learning yielded W^+^ = 2.0, one-sided p ≈ 1, and rank-biserial r = -0.9914 (95% seed bootstrap CI [-1.0000, -0.9484]). The anatomical graph was slower in **29 of 30** paired seeds (median paired null-minus-real difference -318.75 updates; post hoc crossed seed-and-null-bank pigeonhole bootstrap 95% sensitivity interval [-398.5, -243.5]; Owen, 2007).

**Figure 2.**
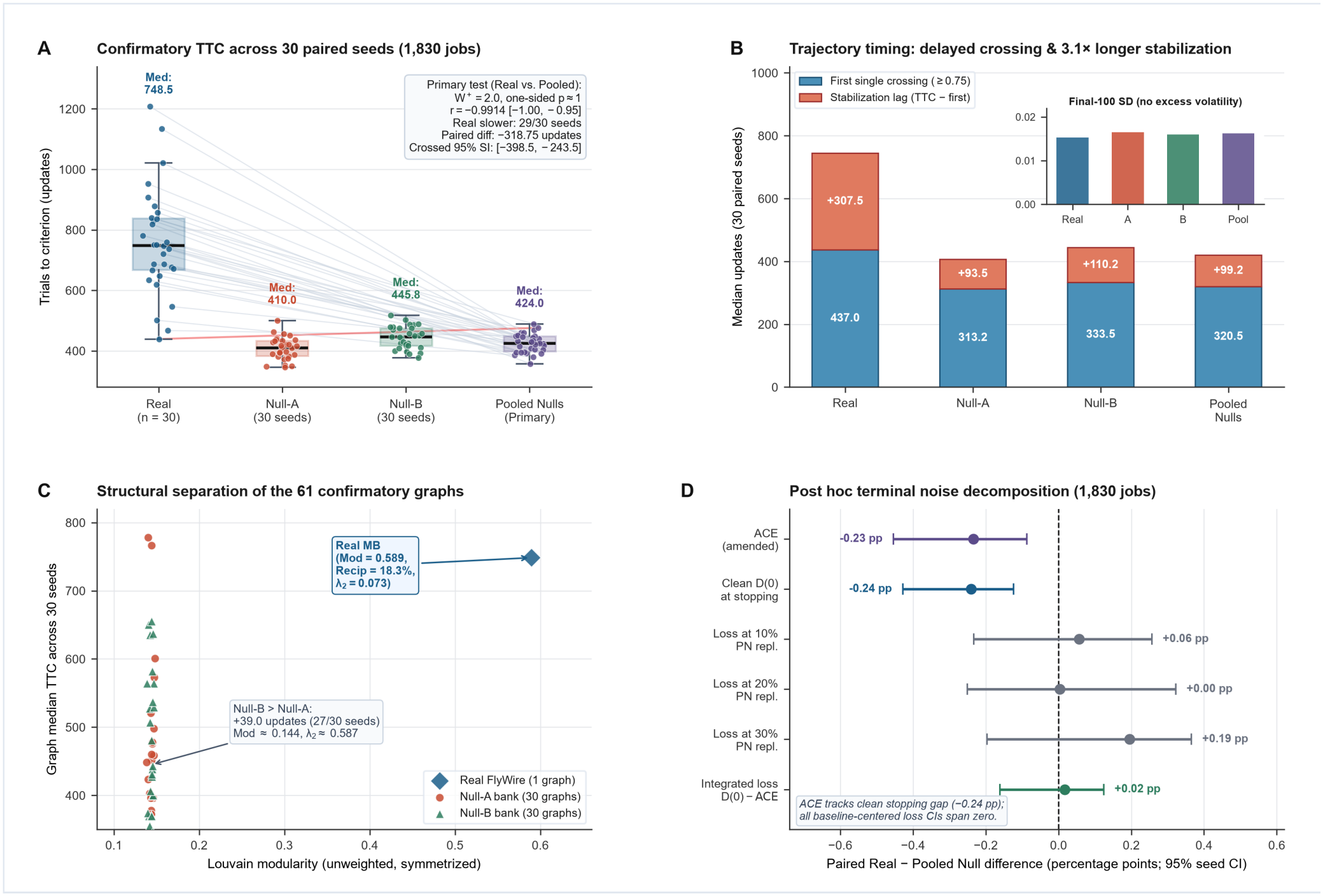
Preregistered confirmatory slowdown and post hoc diagnostics under global backpropagation (GraphSAGE-max, 30 paired seeds, 1,830 jobs). *(A)* Paired seed-level trials to criterion (TTC) showing slower convergence for the real connectome in 29/30 seeds (r = -0.9914). *(B)* Stabilization lag (TTC - first crossing) and late-window trajectory volatility. *(C)* Relationship between unweighted Louvain modularity and median TTC across the 61 confirmatory graphs (real modularity 0.589 vs. null median 0.144). *(D)* Post hoc dose-by-dose decomposition of terminal frozen-model noise sensitivity (0–30% PN replacement).

All three secondary confirmatory outcomes moved in the same direction (BH-adjusted): first single crossing ≥ 0.75 (real median 437.0 vs. null 320.5; r = -0.9914), cap-normalized AUC over 2,000 updates (real 0.720 vs. null 0.742; r = -0.9914), and terminal area under the noise curve (ACE: real 0.713 vs. null 0.715; difference -0.00234, two-sided BH p = 0.011). Post hoc decomposition showed that the tiny ACE difference reflected clean terminal discrimination (-0.00240) rather than baseline-centered perturbation loss (+0.00017, 95% CI spanning zero; Figure 2D). Structurally, global rewiring reduced Louvain modularity from 0.589 to 0.144 and raised the largest-component normalized Laplacian spectral gap λ_2_ from 0.073 to 0.586 (Figure 2C), accelerating global message mixing under Adam.

Exploratory 768-update crossed-layer interventions across 16 seeds from two compute cohorts (10 MoLab seeds + 6 Kaggle seeds; 592 jobs) revealed that rewiring reversed sign by computational depth: replacing only GraphSAGE layer 1 (**NR**) outperformed replacing only layer 2 (**RN**) in **16/16 seeds** (cohort medians relative to real/real: +2.47 and +3.49 pp for NR vs. -1.97 and -0.75 pp for RN; descriptive all-16 synthesis +2.86 vs. -1.57 pp; Figure 3). However, frozen-weight graph exchanges on six archived Kaggle seeds at update 768 collapsed native discrimination from 0.796 (NR) and 0.742 (RN) to 0.498 and 0.502 (paired interaction +52.70 pp; +52.52 pp on 128 fresh cues), and replacing a donor with another donor at the *same* layer dropped scores by 27.66 and 20.83 pp (Supplementary Figure S1). Additional controls established pathway-turnover confounds in role-constrained rewires, forward invisibility of PN→KC partner identity under shared role features (Supplementary Figure S2), and panel-dependent prelearning odor geometry without a stable anatomical advantage across three measured PN panels (Seki 2017, Badel 2016, Yang 2023) plus a missed fly-recruitment calibration tolerance on Chan et al. (2026) (8.01 vs. 6.24 pp MAE; Supplementary Figure S3).

**Figure 3.**
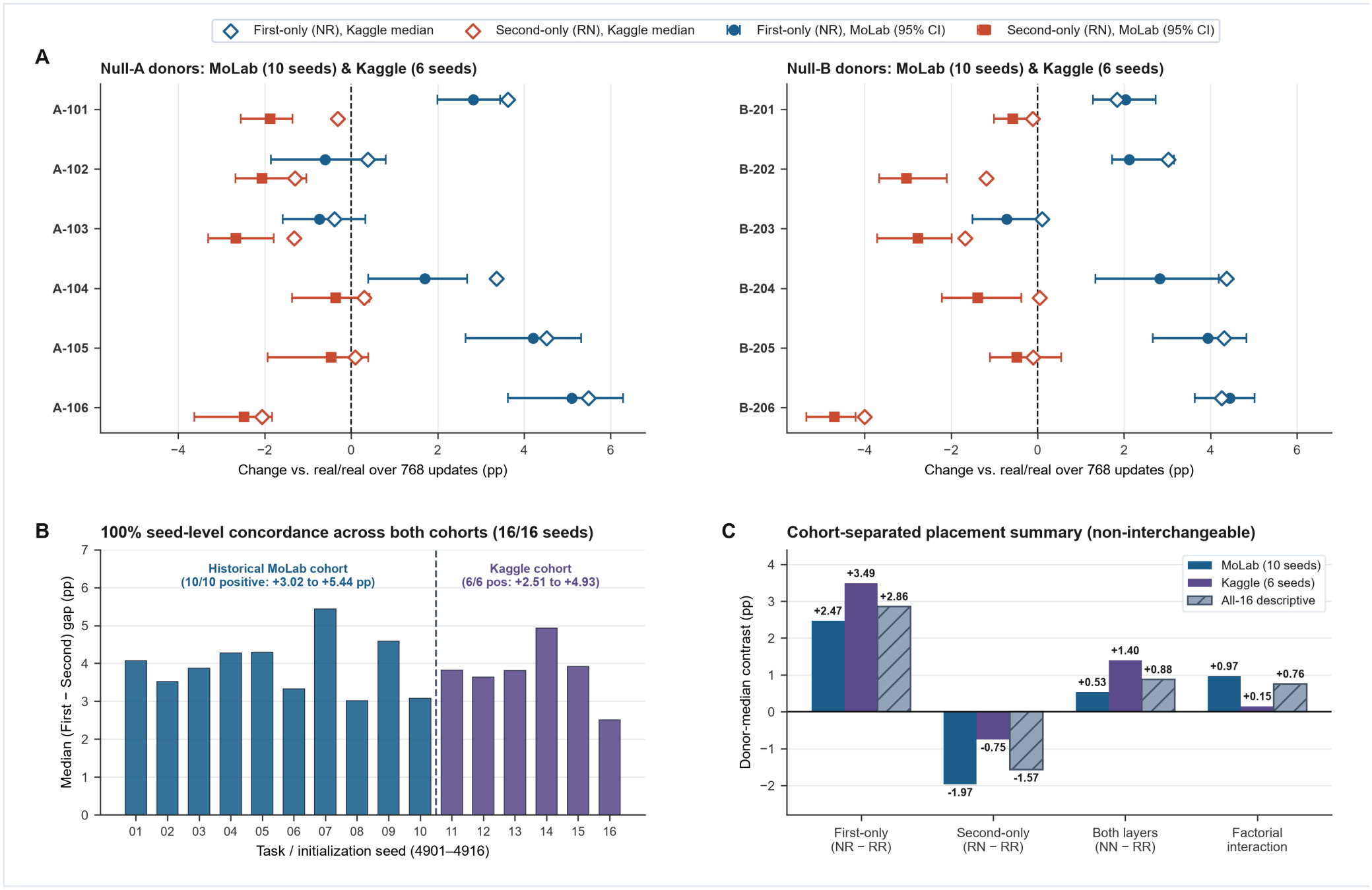
Exploratory crossed-layer rewiring interventions under GraphSAGE-max across 16 seeds (10 MoLab + 6 Kaggle; 592 jobs). Rewiring layer 1 alone (**NR**) consistently improved 768-update mean discrimination relative to real/real (**RR**), whereas rewiring layer 2 alone (**RN**) reduced performance in 16/16 seeds.

### 2.2 Part II: Local three-factor dopamine plasticity reverses the topological ranking across physiological parameter space

Part I used supervised end-to-end backpropagation without biological dopamine modulation. We next asked what happens on the **exact same FlyWire FAFB v783 substrate** ( `mb_substrate_v783.npz`, SHA-256 `61d388d4c2ce2982…` ) when global backpropagation is replaced by a biophysical recurrent rate model of the KC–MBON–DAN circuit governed by local three-factor anti-Hebbian plasticity (Jiang & Litwin-Kumar, 2021, Eq. 4), where KC→MBON synapses depress when presynaptic KC activity precedes compartment-specific dopamine drive (D_m_). Automated sanity gates confirmed zero drift without unconditioned stimulus (max|Δ w| = 0.000000), forward pairing LTD (mean Δ w = -0.00278), and backward pairing LTP (mean Δ w = +0.00239).

Direct anatomical inspection of the 277 DANs (261 PAM, 16 PPL1) and 96 MBONs (23 GLUT, 51 ACh, 17 GABA, 5 unassigned) quantified a 21.58× **opponent compartment segregation odds ratio** ( `PAM→GLUT / PAM→AP × PPL1→AP / PPL1→GLUT` ) in the real connectome, compared with 1.45× in Null-A, 1.77× in Null-B, 1.09× in role-preserving compartment-scrambled `Null-C`, and 1.44× in `Ablation-DM` (scrambling DAN→MBON alone).

Across 61 validated topologies (1 Real + 6 families × 10 graphs) and 30 paired seeds under biological postsynaptic floor normalization ( `bio_floor` ), **switching to local three-factor plasticity completely inverted the ranking from Part I** (Figure 4; Table 1). On Dual-Valence Opponent conditioning ( `Task 3` ), the real connectome achieved **0.975** held-out accuracy on the fixed transmitter valence readout ( `tx_23_68` ) and **0.925** on the behavior-anchored Rubin & Aso (2024) six-cell readout ( `assay_6cell` ), decisively outperforming `Null-A` (0.837 / 0.613), `Null-B` (0.950 / 0.638), and `Null-C` (0.150 / 0.550; Real vs. Null-C Δ = +0.850 and +0.369, r = +1.00, p ≤ 1.7 × 10^-6^, **30/30 seeds**). Single-pathway ablations pinned the causal mechanism to DAN→MBON wiring: scrambling DAN→MBON alone ( `Ablation-DM` ) collapsed `Task 3` accuracy from 0.975 to **0.244** on `tx_23_68` and from 0.925 to **0.363** on `assay_6cell` (30/30 seeds), whereas scrambling MBON→DAN/MBON feedback ( `Ablation-FB` ) left first-order conditioning intact (1.000 / 0.938). By contrast, scrambling KC→MBON alone ( `Ablation-KM`, preserving the 21.58× DAN→MBON block) slightly *improved* uniform synthetic cues on `tx_23_68` (1.000) while reducing `assay_6cell` accuracy on aversive ( `Task 1 : 0.725` vs. `Real 0.875`) and reversal ( `Task 4` : 0.550 vs. Real 0.625) tasks.

**Figure 4.**
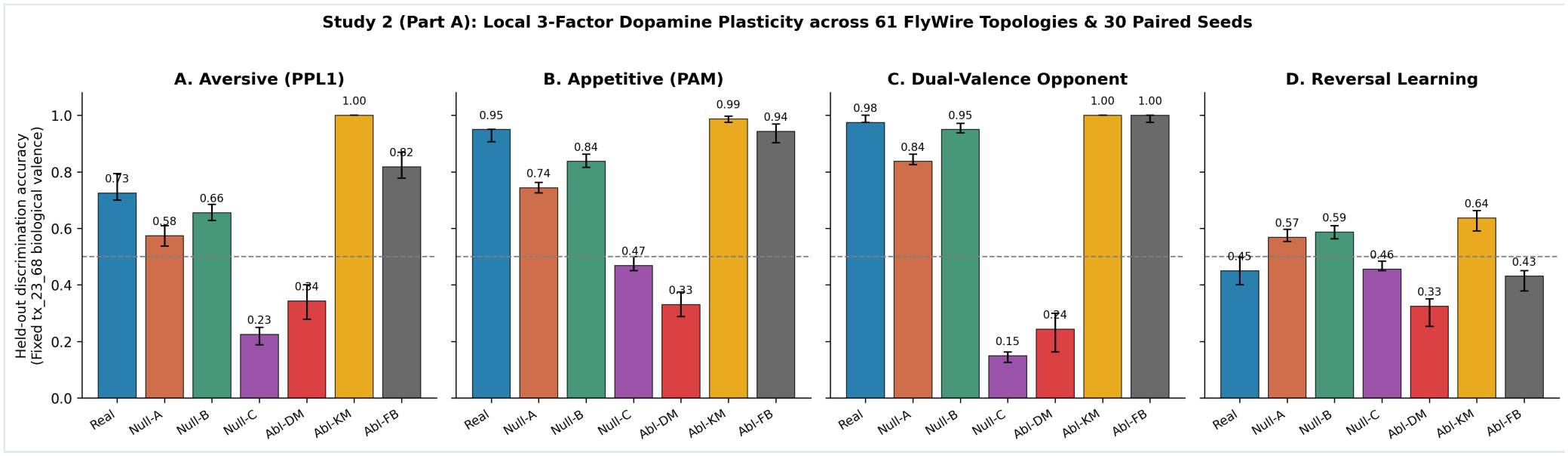
Part II (Study 2, Part A): Local three-factor dopamine plasticity across 61 FlyWire topologies and 30 paired seeds under `bio_floor` normalization ( `tx_23_68` fixed valence readout). Real FlyWire strongly outperforms Null-A, Null-B, Null-C, and `Ablation-DM` on aversive ( `A` ), appetitive ( `B` ), and dual-valence opponent ( `C` ) conditioning, while exhibiting pure-LTD saturation during reversal without homeostatic decay ( `D` ).

**Table 1.** Part II (Study 2, Part A) median held-out accuracy across 30 paired seeds under `bio_floor` normalization (η = 0.15, g_fb_ = 0.5, p_KC_ = 0.10).

| Task | Readout | Real | Null-A | Null-B | Null-C | Abl-DM | Abl-KM | Abl-FB | Real vs. Null-C (30 seeds) |
|---|---|---|---|---|---|---|---|---|---|
| **T1: Aversive (PPL1)** | tx_23_68 | **0.725** | 0.575 | 0.656 | 0.225 | 0.344 | 1.000 | 0.819 | Δ=+0.531, r=+1.00, p=1.7× 10<sup>-6</sup> (30/30) |
| **T1: Aversive (PPL1)** | assay_6cell | **0.875** | 0.538 | 0.381 | 0.219 | 0.562 | 0.725 | 0.900 | Δ=+0.644, r=+1.00, p=1.7× 10<sup>-6</sup> (30/30) |
| **T2: Appetitive (PAM)** | tx_23_68 | **0.950** | 0.744 | 0.837 | 0.469 | 0.331 | 0.988 | 0.944 | Δ=+0.469, r=+1.00, p=1.7× 10<sup>-6</sup> (30/30) |
| **T3: Dual-Valence** | tx_23_68 | **0.975** | 0.837 | 0.950 | 0.150 | 0.244 | 1.000 | 1.000 | Δ=+0.850, r=+1.00, p=1.6× 10<sup>-6</sup> (30/30) |
| **T3: Dual-Valence** | assay_6cell | **0.925** | 0.613 | 0.638 | 0.550 | 0.363 | 0.962 | 0.938 | Δ=+0.369, r=+1.00, p=1.7× 10<sup>-6</sup> (30/30) |
| **T3: Dual-Valence** | linear_96 | **1.000** | 1.000 | 1.000 | 1.000 | 1.000 | 1.000 | 1.000 | Δ=0.000 (ceiling across all topologies) |
| **T4: Reversal (**λ=0**)** | tx_23_68 | 0.450 | 0.569 | 0.587 | 0.456 | 0.325 | 0.638 | 0.431 | Δ=-0.025, r=-0.05, p=0.83 (14/30) |
| **T4: Reversal (**λ=0**)** | assay_6cell | **0.625** | 0.469 | 0.513 | 0.500 | 0.575 | 0.550 | 0.569 | Δ=+0.125, r=+1.00, p=4.2× 10<sup>-6</sup> (27/30) |

Two essential controls sharpened this interpretation (Figure 5). First, a fitted, topology-agnostic 96-MBON Ridge linear decoder ( `linear_96` ) reached **1.000** across *every* null and ablation family, proving that rewired graphs still form linearly separable MBON population representations; what FlyWire’s DAN→MBON topology provides is **innate alignment with fixed downstream behavioral valence axes** without requiring a learned decoder. Second, under strict unit-L1 normalization ( `strict_unit`, removing postsynaptic DAN in-degree scaling), `tx_23_68` proved scale-sensitive ( `T3` Real dropped to 0.600), whereas the behavior-anchored `assay_6cell` readout remained completely invariant: Real still defeated `Null-C` and `Ablation-DM` in **30/30 seeds** across `T1` (0.700 vs. 0.213 / 0.200), `T3` (0.775 vs. 0.475 / 0.175), and `T4` reversal (0.625 vs. every null and ablation, all r ≥ +0.91).

**Figure 5.**
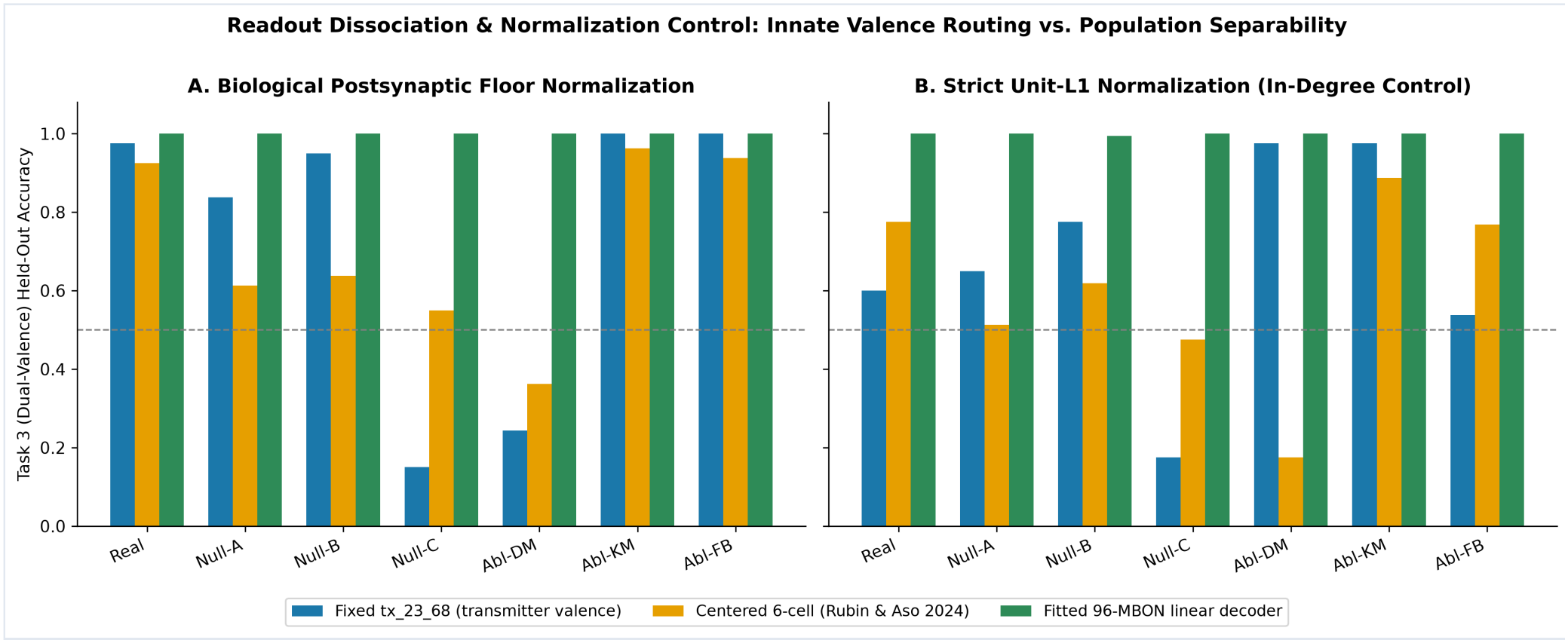
Readout dissociation and normalization control on Task 3 (Dual-Valence, 30 seeds). *(A)* Under `bio_floor`, Real FlyWire excels on both fixed behavioral axes ( `tx_23_68`, `assay_6cell` ), whereas Null-C and Abl-DM collapse while `linear_96` remains at 1.000 across all graphs. *(B)* Under `strict_unit` (removing in-degree scaling), `tx_23_68` is normalization-sensitive while `assay_6cell` remains robust across every contrast.

To address Liu’s (2026) physiological-parameter critique, we swept a full 27-point grid crossing learning rate η ∈ 0.05, 0.15, 0.40, recurrent gain g_fb_ ∈ 0.0, 0.5, 1.5, and KC sparsity p_KC_ ∈ 0.05, 0.10, 0.20 (15 seeds × 5 nulls/family; Figure 6). On Dual-Valence conditioning ( `Task 3` ), Real FlyWire outperformed Null-A, Null-C, And `Ablation-DM` at **27/27 grid points** on both `tx_23_68` (median Δ = +0.750 vs. Null-C ) and `assay_6cell` (median Δ = +0.400). On zero-decay reversal ( Task 4 ), `tx_23_68` won only 4/27 points against Null-C (only at low η = 0.05, where LTD did not saturate synapses at zero), whereas `assay_6cell` still won **27/27** against Null-A, Null-B, Null-C, and Ablation-KM and **26/27** against `Ablation-DM` .

**Figure 6.**
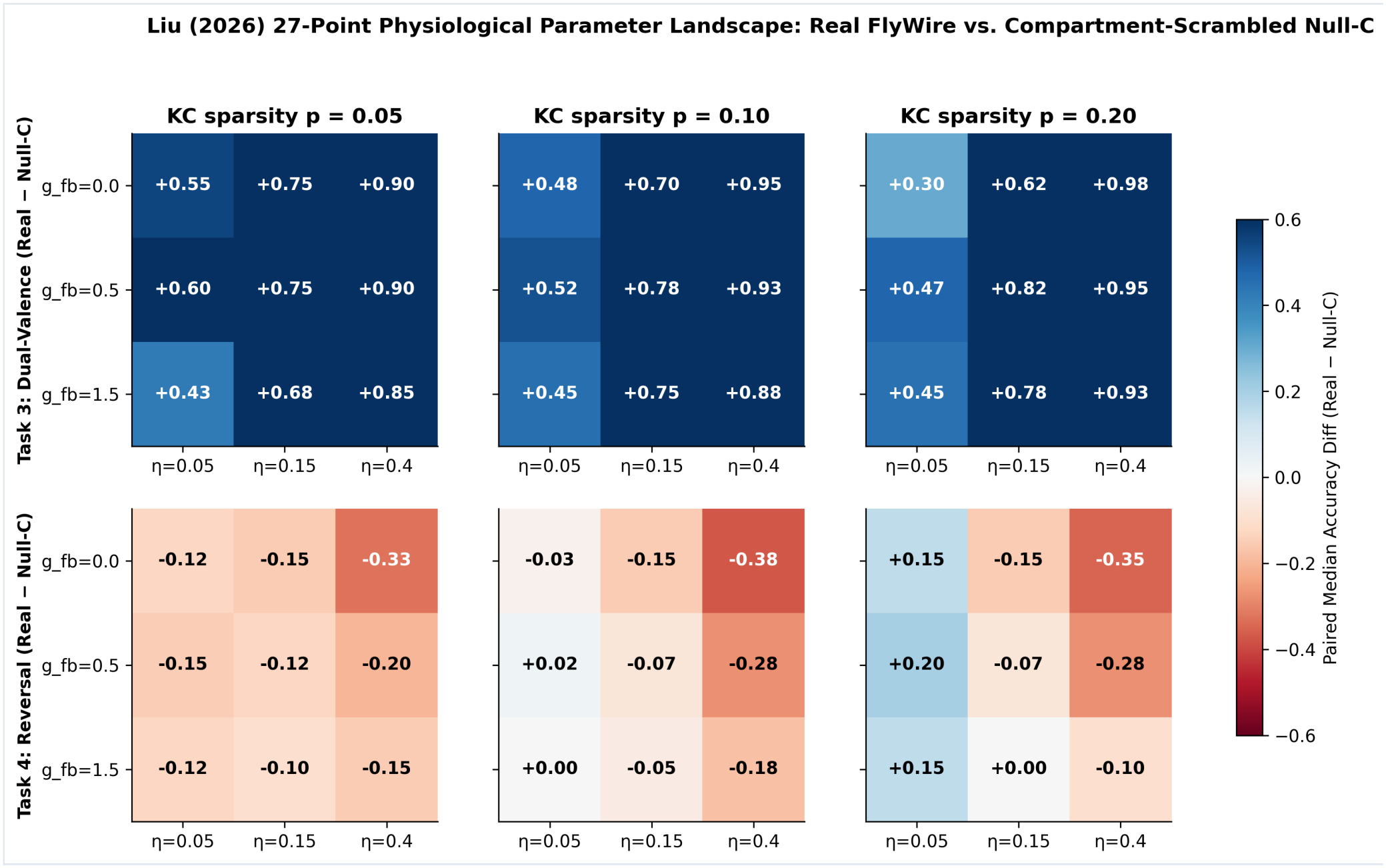
Part II (Study 2, Part B): Physiological parameter landscape (η × g_fb_ × p_KC_, 27 configurations) showing paired median accuracy differences (Real - Null-C on `tx_23_68` ). Top row: Real wins 27/27 configurations on Dual-Valence conditioning ( `+0.30 to +0.98` ). Bottom row: pure-LTD reversal saturation without homeostatic decay at high η.

### 2.3 Part III: Specialist controls isolate coarse valence blocks, validate real biological odors, and resolve reversal via synaptic homeostasis

Part II raised four specialist questions that we tested in a dedicated control suite ( `Study 2B`, 30 paired seeds per experiment):

1. **Coarse valence blocks vs. fine sub-compartments ( `Null-D` and `Null-D_DM` ):** We generated two new degree-preserving null families that hold the empirical `21.5787×` coarse valence-block odds ratio exact to machine precision ( `PAM→GLUT, PAM→AP, PPL1→GLUT, PPL1→AP` ) while scrambling fine sub-compartment identity (reducing target-edge retention to 20.4–26.7%). On single-timescale Dual-Valence conditioning ( `bio_floor` ), `Null-D` and `Null-D`_DM completely recovered performance: both reached **1.000** on `tx_23_68` (vs. Real 0.984) and **0.859 / 0.906** on `assay_6cell` (vs. Real 0.906; Real vs. `Null-D`_DM p = 0.125; Supplementary Figure S4). Thus, for single-timescale associative routing, the mesoscale 21.58× valence block is sufficient and fine sub-compartment matching is unnecessary.
2. **Generalization to real measured *Drosophila* PN recordings ( `Seki 2017, Badel 2016`, Yang 2023 ):** Projecting empirical PN firing/calcium response tables through the fixed FlyWire S_r_ matrix with trial-to-trial jitter (30 real odor pairs per dataset) did not weaken the biophysical advantage—it drove **Real** FlyWire to 1.000 median accuracy on both `tx_23_68` and `assay_6cell` across **all three datasets** (Figure 7). In stark contrast, Null-C and `Ablation-DM` collapsed to **0.000** on `tx_23_68` in every dataset (p ≤ 2.39 × 10^-6^, 26–29/30 pairs), Null-A collapsed to **0.271–0.406** on `assay_6cell` (p ≤ 7.67 × 10^-6^, 28–29/30), and on natural **Yang 2023** odors `Ablation-DM` fell to **0.469** on `assay_6cell` (p = 5.92 × 10^-5^). **`Null-D` and `Null-D`_DM** also reached 1.000 across all three biological odor panels. This creates a direct empirical contrast with Part I, where the exact same three PN datasets yielded no stable anatomical advantage under backpropagation or linear projection.
3. **Zero-forgetting continual learning:** Training sequentially on disjoint Pair 1 followed by Pair 2 without revisiting Pair 1 yielded **0.000 median forgetting** for Real FlyWire alongside **1.000** joint accuracy on `tx_23_68` (vs. `Null-C` 0.094, `Ablation-DM` 0.125, Null-A 0.855; all 30/30 seeds, p ≤ 1.69 × 10^-6^) and **0.953** joint accuracy on `assay_6cell` (vs. Null-A 0.441, Null-C 0.547, `Ablation-DM` 0.348; all 30/30, p ≤ 1.71 × 10^-6^; Figure 8A). Sparse KC coding (p_KC_ = 0.10) plus strictly local updates eliminated interference across all topologies ( `Forgetting = 0.000` ), while the 21.58× valence block guaranteed accurate joint behavioral routing.
4. **Homeostatic synaptic recovery resolves reversal saturation:** Introducing biologically realistic per-trial homeostatic drift toward baseline w_0_ = 1 (λ ∈ 0.00, 0.02, 0.05) with or without 12-pair CS-only omission ( `ext0 / ext1` ) immediately solved Part II’s reversal bottleneck (Figure 8B). At λ = 0.00, Real `tx_23_68` remained stuck at 0.344 (0.375 with omission). Adding just λ = 0.02 jumped Real reversal accuracy by **+57.8 to +62.5 percentage points** to **0.922** ( `ext0` ) and **0.969** ( `ext1` )—and lifted `assay_6cell` from 0.641 to **0.781–0.797**. Under the exact same homeostatic drift, Null-C (0.344–0.469) and `Ablation-DM` (0.281–0.477) stayed trapped below chance in **30/30 seeds** (p ≤ 1.71 × 10^-6^). Flexible reversal therefore requires both synaptic homeostasis and opponent valence-block wiring.

**Figure 7.**
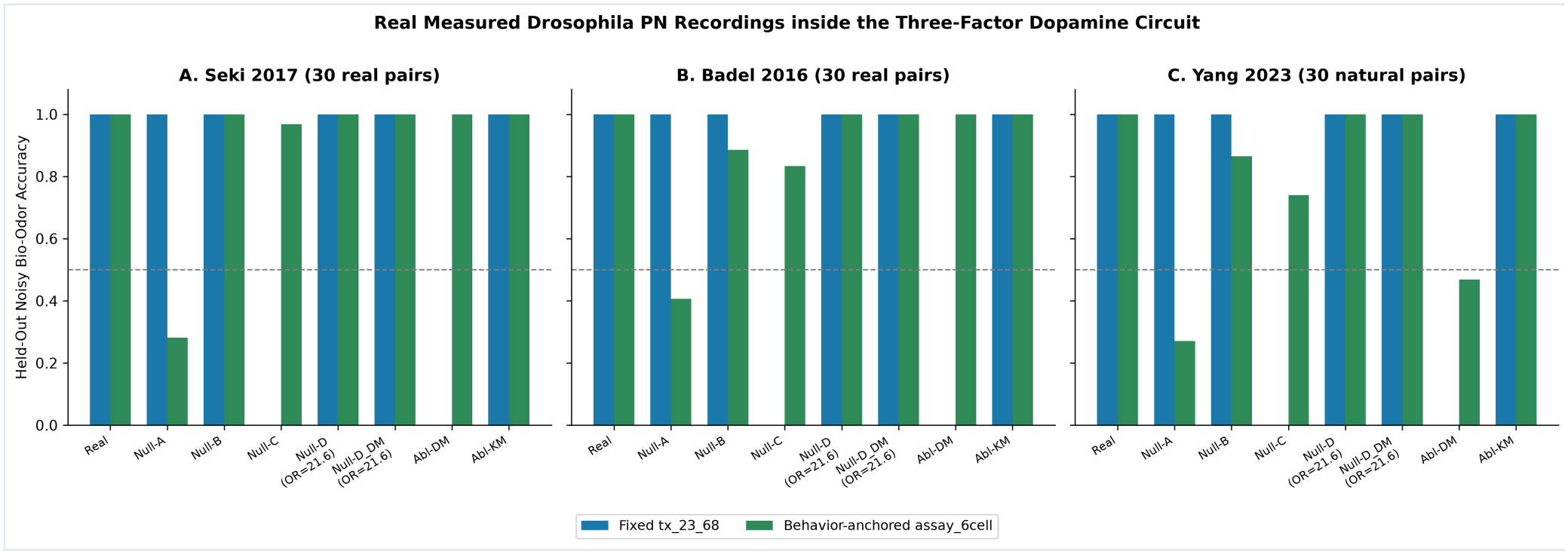
Part III (Study 2B, Exp 2): Held-out noisy discrimination across three empirical *Drosophila* PN odor datasets projected through FlyWire S_r_ (30 real odor pairs each): Seki 2017 ( `A`, 146 PNs), Badel 2016 ( `B`, 155 PNs), and Yang 2023 natural `megamat` odors ( `C`, 106 PNs). Real FlyWire and coarse valence-block-preserving `Null-D` achieve 100% accuracy across all panels, whereas `Null-C` and `Abl-DM` collapse to 0% on `tx_23_68` and `Null-A` collapses to 27–41% on `assay_6cell`

**Figure 8.**
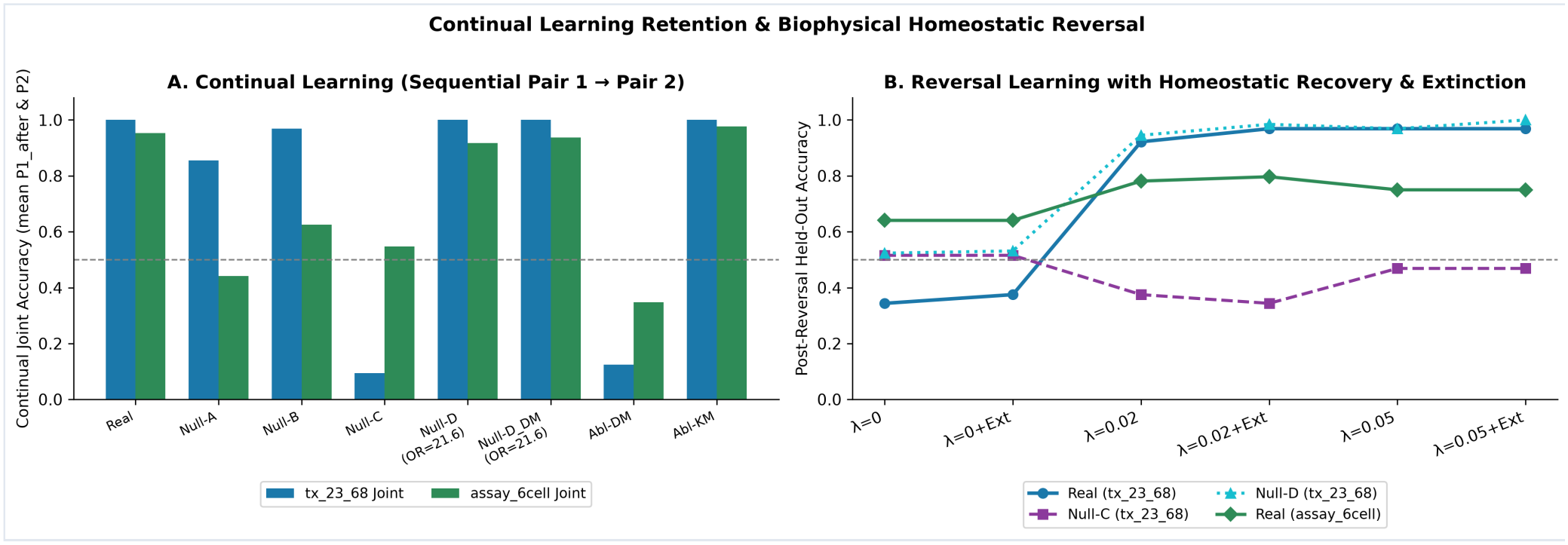
Part III (Study 2B, Exp 3): *(A)* Sequential continual learning (Pair 1 → Pair 2) showing 100% ( `tx_23_68` ) and 95.3% ( `assay_6cell` ) joint retention with zero forgetting in Real FlyWire versus collapse in `Null-C` and `Abl-DM`. *(B)* Reversal learning across homeostatic recovery rates λ ∈ 0, 0.02, 0.05 with and without omission extinction: λ = 0.02 rescues Real FlyWire ( `34.4% → 92.2–96.9%` ) while `Null-C` remains below chance.

### 2.4 Part IV: Mechanistic dissection reveals biological feedback alignment, multi-timescale compartment segregation, and recurrent second-order conditioning

Three fundamental questions remained after Parts I–III: (H1) does the sign flip between Part I and Part II persist when global backpropagation and local three-factor plasticity are run on the **exact same circuit** and can it be explained mathematically? (H2) if coarse 2-block `Null-D` suffices for single-timescale tasks, what computational function requires FlyWire’s **15 fine anatomical compartments**? and (H3) what computational function requires FlyWire’s **direct recurrent** MBON →DAN **(6,372 synapses) and** MBON →MBON **(23,911 synapses)** pathways? We answered all three in a unified GPU suite ( Study 2C, 30 paired seeds × 10 nulls/family).

#### H1: Direct learning-rule bridge and biological feedback alignment

We first computed the exact cosine similarity cosθ = ⟨ Δ W_3f_, -∇_W_ ℒ ⟩ / (‖Δ W_3f_‖_F_ ‖∇_W_ ℒ‖_F_) and modified-synapse sign agreement between local three-factor updates and exact behavioral loss gradients on the identical KC–MBON–DAN circuit across synthetic cues and all three measured PN datasets ( Seki, Badel, Yang ; Figure 9A; Table 2). Real FlyWire exhibited strong positive gradient alignment on `tx_23_68` (+0.266 **to** +0.297, sign agreement **61.0–65.6%**) and even stronger alignment on `assay_6cell` (+0.519 **to** +0.684, sign agreement **79.7–94.1%**), beating Null-A, Null-C (+0.020 to +0.029 on `tx_23_68` ), and `Ablation-DM` (+0.013 to +0.023) in **30/30 seeds** (r = +1.000, p = 1.86 × 10^-9^ on `tx_23_68` ; 27–30/30, p ≤ 2.05 × 10^-7^ on `assay_6cell` ). Across all three biological PN panels, Real also modestly outperformed `Null-D` and `Ablation-KM` on `tx_23_68` alignment (28–30/30, p ≤ 3.54 × 10^-8^) while matching `Null-D`_DM (p ≥ 0.096), indicating a subtle contribution of biological KC→MBON connectivity to real-odor gradient alignment.

**Figure 9.**
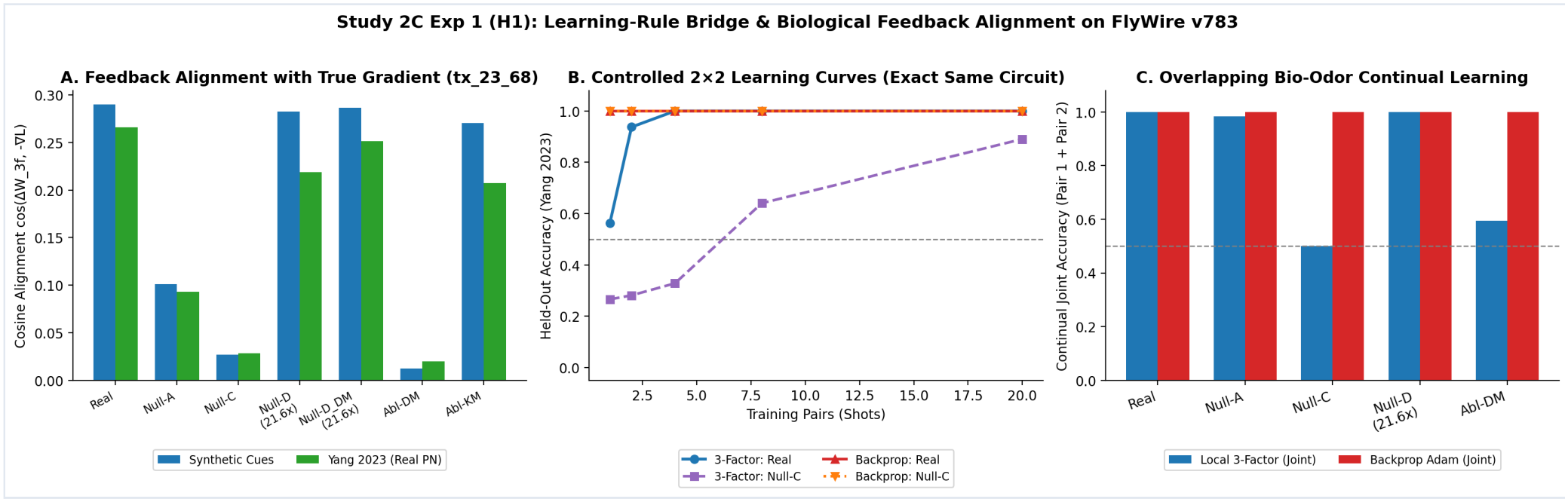
Part IV (Study 2C, H1): *(A)* Cosine feedback alignment cos(Δ W_3f_, -∇ℒ) on synthetic cues and natural `Yang 2023` odors ( `tx_23_68` ). *(B)* Controlled 2 × 2 few-shot learning curves on `Yang 2023` using the exact same FlyWire circuit: Backprop (Adam) collapses `Real` and `Null-C` together at 1.000, whereas Local 3-Factor separates them sharply. *(C)* Overlapping natural-odor continual learning confirming topology erasure under Adam versus strong topological dependence under local three-factor plasticity.

**Table 2.** Biological feedback alignment (cosθ and modified-synapse sign agreement) between local three-factor updates and exact behavioral loss gradients across 30 paired seeds/odor pairs.

| Dataset | Readout | Real (cosθ / sign) | Null-A | Null-C | Abl-DM | Null-D | Real vs. Null-C / Abl-DM |
|---|---|---|---|---|---|---|---|
| **Synthetic** | tx_23_68 | **+0.290** (65.6%) | +0.101 | +0.027 | +0.013 | +0.283 | 30/0, p = 1.86 × 10<sup>-9</sup> |
| **Seki 2017** | tx_23_68 | **+0.297** (62.3%) | +0.101 | +0.020 | +0.014 | +0.249 | 30/0, p = 1.86 × 10<sup>-9</sup> |
| **Badel 2016** | tx_23_68 | **+0.269** (61.0%) | +0.089 | +0.023 | +0.023 | +0.226 | 30/0, p = 1.86 × 10<sup>-9</sup> |
| **Yang 2023** | tx_23_68 | **+0.266** (61.2%) | +0.093 | +0.029 | +0.020 | +0.219 | 30/0, p = 1.86 × 10<sup>-9</sup> |
| **Synthetic** | assay_6cell | **+0.558** (94.1%) | +0.215 | +0.288 | +0.123 | +0.626 | 29–30/30, p ≤ 3.73 × 10<sup>-9</sup> |
| **Yang 2023** | assay_6cell | **+0.592** (85.9%) | +0.223 | +0.195 | +0.230 | +0.516 | 27–30/30, p ≤ 8.01 × 10<sup>-8</sup> |

Running global backpropagation ( `Adam` and `SGD` ) directly against local three-factor plasticity on the **exact same circuit** with natural Yang 2023 odors confirmed the controlled 2 × 2 dissociation (Figure 9B–C). Under Backprop (Adam), every topology—including `Null-C` and `Ablation-DM` —reached **1.000** by 4 shots and **1.000** on overlapping biological-odor continual learning (Pair 1 → Pair 2, zero forgetting), erasing topology completely. Under `Backprop (SGD)` on `assay_6cell` (20 shots), rewired nulls ( `Null-A 0.875`, `Ablation-KM` 0.875) actually outperformed Real (0.719; p ≤ 0.043), reproducing Part I’s backpropagation penalty on the exact same rate circuit. Under **Local 3-Factor Plasticity** on that identical circuit, Real reached **1.000** by 4 shots (vs. `Null-C` 0.328, p = 2.33 × 10^-5^; `Ablation-DM` 0.281, p = 2.56 × 10^-5^) and **1.000** joint accuracy on overlapping Yang 2023 continual learning (0.000 forgetting, vs. `Null-C` 0.500, 30/0, p = 1.55 × 10^-6^; `Ablation-DM` 0.594, 28/0, p = 3.75 × 10^-6^).

#### H2: Multi-timescale STM vs. LTM compartment segregation breaks coarse `Null-D`

Anatomical partitioning of FlyWire FAFB v783 into canonical short-term ( `STM :PAM01/02/03/05/06/07/08/12/13/14` rightarrow `MBON01/03/04/05; PPL101/102/103` rightarrow `MBON11/12/20/31/32/35` ) and long-term ( `LTM : PAM04/09/10/11 rightarrow MBON02/06/07` ; `PPL104/105/106 rightarrow MBON13/14/16/17/18/19/23/28` ) compartments (Aso & Rubin, 2016; Ichinose et al., 2015; Li et al., 2020) uncovered an extreme structural invariant **inside** each valence block: Haldane-corrected STM/LTM segregation odds ratios of 332,589× **in PAM** ( `4,925` STM→STM and `3,899` LTM→LTM synapses vs. `10` and `5` cross-timescale synapses) and 874,294× **in PPL1** ( `3,227` and `1,828` matched vs. `0` and `13` cross-timescale synapses). In `Null-D` and `Null-D`_DM, while the coarse valence odds ratio remained fixed at exactly 21.58×, both STM/LTM odds ratios collapsed to 1.1–1.8×.

We tested two biophysical multi-timescale protocols across 30 paired seeds (Figure 10): -**Protocol H2-A (MBON-intrinsic postsynaptic kinetics):** When fast and slow timescales were assigned strictly postsynaptically to MBON compartments, coarse `Null-D` and `Null-D_DM` still matched Real at 1.000 across simultaneous LTM retention and volatile STM reversal, while Null-C (0.516) and `Ablation-DM` (0.500) failed (Figure 10A). - **Protocol H2-B (100% uniform global US + DAN-intrinsic dual-trace kinetics; Aso et al., 2019):** When external US activated all PAMs or all PPL1s uniformly (zero hand-routing of reinforcement) and STM DANs drove a fast-decaying synaptic trace (η = 0.25, λ = 0.10) while LTM DANs drove a slow-consolidating trace (η = 0.03, λ = 0.001) onto whichever MBONs they innervated, a dramatic separation emerged during same-odor counter-conditioning (40 spaced trials → 25 rest steps → 6 brief counter-conditioning trials; Figure 10B). **Real FlyWire simultaneously reversed STM ( 1.000 ), preserved original LTM uncontaminated ( `1.000`, Dual Index 1.000 ), and exhibited delayed spontaneous recovery ( `1.000` )**. Under the exact same uniform US, **`Null-D` collapsed on Immediate** LTM Retention to `0.094` (Δ = +0.906, r = +1.000, p = 7.83 × 10^-6^, 26/0 non-tied wins; Dual Index 0.547, 28/0, p = 3.54 × 10^-6^), and **`Null-D`_DM** (with `KC→MBON` **100% intact) collapsed to `0.031`** (Δ = +0.969, r = +1.000, p = 5.56 × 10^-6^, 26/0; Dual Index 0.500 ). Meanwhile, Ablation-KM (keeping fine `DAN→MBON` intact, STM/LTM OR >332,000×) remained at **1.000**. This identifies the exact computational boundary where FlyWire’s fine 15-compartment wiring outperforms coarse 2-block `Null-D` .

**Figure 10.**
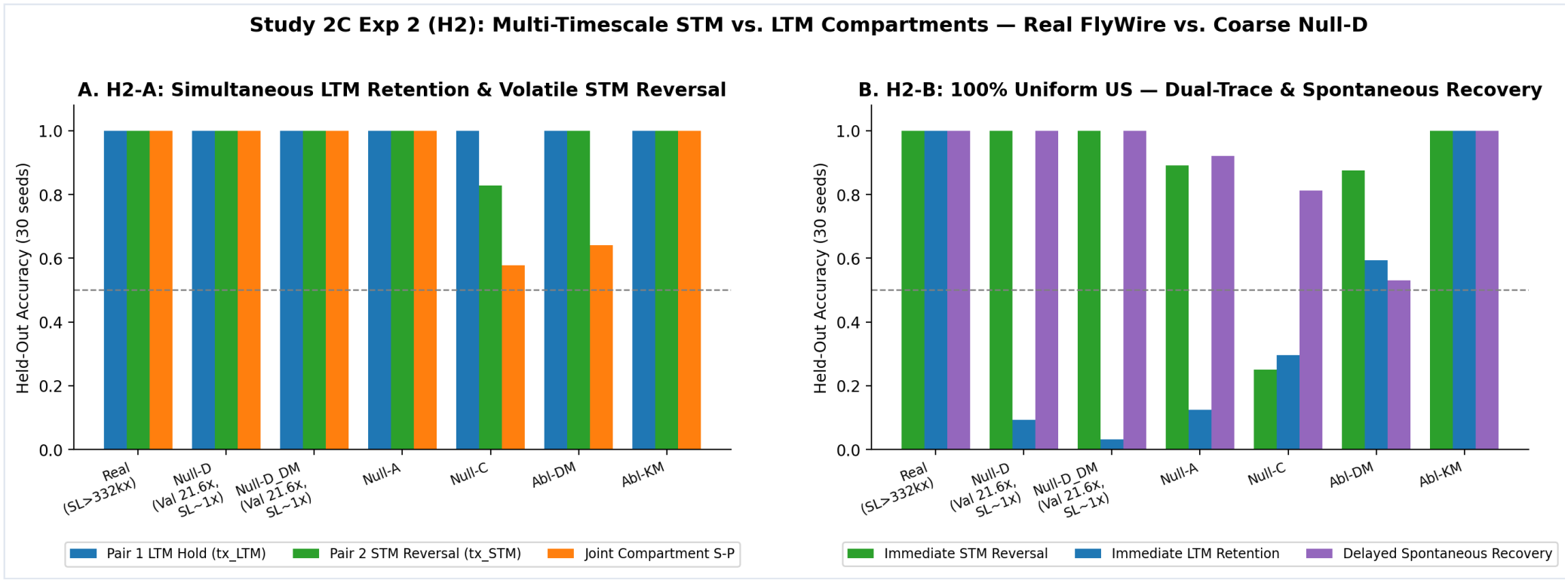
Part IV (Study 2C, H2): *(A)* Protocol H2-A (MBON-intrinsic postsynaptic kinetics): coarse **`Null-D`** still matches Real ( `1.000` ). *(B)* Protocol H2-B (100% uniform external US + DAN-intrinsic dual-trace kinetics): Real FlyWire and `Abl-KM` (intact DAN→MBON, STM/LTM OR >332,000×) maintain simultaneous Immediate STM Reversal ( `1.000` ) and Immediate LTM Retention ( `1.000` ), whereas coarse valence-preserving **`Null-D`** ( `0.094` ) and **`Null-D`_DM** ( 0.031 ) suffer severe cross-timescale LTM overwriting.

#### H3: Direct MBON →DAN recurrence drives second-order conditioning without external US

Finally, we tested whether FlyWire’s direct recurrent blocks—MBON→DAN (6,372 signed synapses) and MBON→MBON (23,911 signed synapses)—play a causal role when external US is absent, sweeping feedback gain g_fb_ ∈ 0.00, 0.25, 0.50, 1.00 across 30 paired seeds and targeted surgical ablations ( `Real_no_MD`, `Real_no_MM`, `Real_no_FB`, `Ablation-FB`, `Null-D`, `Null-C`, `Ablation-DM` ; Figure 11).

**Figure 11.**
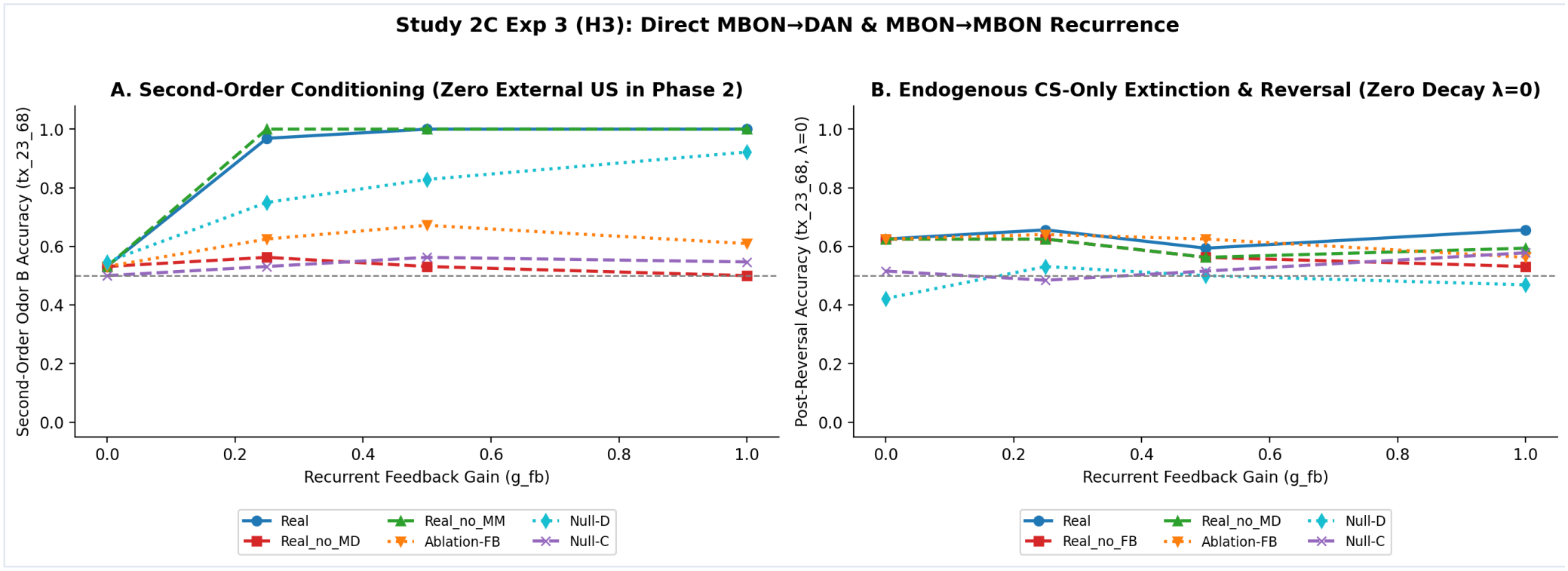
Part IV (Study 2C, H3): *(A)* Baseline-centered second-order conditioning ( `B` + `A` with zero external US in Phase 2) across feedback gain g_fb_: Real FlyWire and `Real_no_MM` reach 100% valence transfer, whereas deleting MBON→DAN ( `Real_no_MD` ) abolishes transfer to chance (50%) and scrambling feedback ( `Ablation-FB` ) drops it to 61–67%. *(B)* Endogenous CS-only extinction and reversal at λ = 0, showing that direct MBON→DAN recurrence alone does not replicate homeostatic reversal recovery.

In **Second-Order Conditioning ( `H3-A` )**, odors A^+^ and A^-^ received first-order PAM/PPL1 conditioning, followed by compound presentation of novel odors (B^+^ + A^+^ and B^-^ + A^-^) with **zero external US**, so all dopaminergic teaching signals on B had to arise endogenously from MBON→DAN prediction shifts relative to naive baseline. On baseline-centered `tx_23_68` discrimination (Figure 11A): -At g_fb_ = 0.00, every topology sat at the exact null control (Δ V_B_ = 0.0000, accuracy 0.500–0.547, all p ≥ 0.75). - At g_fb_ = 0.25, 0.50, 1.00, **Real FlyWire** climbed monotonically to **0.969 (**Δ V = +0.0003 ) → **1.000 (**+0.0006 ) → **1.000 (**+0.0011 ). - **Deleting** MBON →DAN **alone ( `Real_no_MD` ) completely abolished second-order transfer** ( `0.562` → `0.531` → `0.500`, Δ V = 0.0000; Real won **30/30 seeds**, r = +1.000, p ≤ 1.60 × 10^-6^ on accuracy and p = 1.86 × 10^-9^ on Δ V). - **Deleting** MBON →MBON **alone ( `Real_no_MM` ) left second-order transfer intact** ( `1.000` → `1.000` → `1.000` ), confirming that direct MBON→DAN feedback is the necessary and sufficient direct pathway. - **Scrambling recurrent connectivity ( `Ablation-FB` )** severely impaired transfer ( `0.625` → `0.672` → `0.609`, Δ `V` = `+0.0001`; Real won **30/30**, p ≤ 1.72 × 10^-6^), and Real also consistently outperformed `Null-D` ( 0.750 / 0.828 / 0.922, 27–30/30, p ≤ 4.74 × 10^-6^; Δ V 30/30, p = 1.86 × 10^-9^) and Null-C (0.531–0.562, 30/30).

Two honest boundary conditions qualified H3. First, second-order transfer did not emerge on the narrow 6-Cell `assay_6cell` readout ( `0.406–0.438` ), although intact MBON→MBON connections prevented negative drift on `assay_6cell` ( `Real 0.406 vs. Real_no_MM 0.094` at g_fb_ = 1.0, 26/0, p = 7.74 × 10^-6^). Second, in **Endogenous Extinction and Reversal ( `H3-B`,** λ = 0 ), direct MBON→DAN feedback alone did not extinguish A during CS-only omission ( `post_ext = 1.000` ) and provided only a minor bump in zero-decay reversal ( `Real 0.656 vs. Real_no_MD 0.594` at g_fb_ = 1.0, p = 7.81 × 10^-3^; Figure 11B), far below the 96.9% rescue achieved by synaptic homeostasis in Part III.

## 3. Discussion

Synthesizing Parts I through IV resolves an apparent contradiction in connectome-constrained modeling and yields a **four-layer architectural blueprint** of the FlyWire FAFB v783 *Drosophila* mushroom body (Table 3).

**Table 3.** Unified four-layer functional blueprint of the FlyWire FAFB v783 mushroom body connectome established across Parts I–IV.

| Architectural Layer in FlyWire FAFB v783 | Structural Invariant | Behavior Under Global Backprop | Function Unlocked Under Local 3-Factor Plasticity | Decisive Control |
|---|---|---|---|---|
| **1. Sparse** PN→KC **expansion** | p<sub>KC</sub> ≈ 0.10 + local updates | No stable anatomical advantage on Seki/Badel/Yang (Part I) | Zero catastrophic forgetting (0.000) on sequential odor pairs | Part III Exp 3A & Part IV H1C |
| **2. Coarse** DAN→MBON **valence blocks** | 21.58× opponent segregation (PAM→GLUT, PPL1→AP) | Erased by Adam (1.000 all); slows SGD and GraphSAGE-max | **Biological feedback alignment** (cosθ = +0.27 to +0.68, 30/30), 100% vs. 0% on real PN odors, homeostatic reversal (96.9%) | Parts II, III, and IV H1 |
| **3. Fine 15-compartment** DAN→MBON **matching** | 332,589× **(PAM)** & 874,294× **(PPL1)** STM/LTM segregation | Unnecessary on single-timescale tasks (Null-D matches Real) | **Simultaneous LTM retention (1.000) + STM reversal (1.000)** under 100% uniform US | Part IV H2-B: Real 1.000 vs. Null-D 0.094, Null-D_DM 0.031 |
| **4. Direct** MBON→DAN **recurrence** | 6,372 signed feedback synapses | Unused in first-order conditioning (Ablation-FB matches Real) | **Second-order conditioning (1.000) with zero external US** (dissociated from homeostatic reversal) | Part IV H3-A: Real 1.000 vs. Real_no_MD 0.500 (30/30) |

### Why connectome inductive bias depends on the learning rule

A central methodological lesson of this work is that evaluating biological wiring inside a global backpropagation benchmark can invert its true biological utility. In Part I, the real connectome’s high modularity (0.589 vs. 0.144) and small spectral gap (λ_2_ = 0.073 vs. 0.586) slowed GraphSAGE-max convergence in 29/30 seeds, and on the identical rate circuit in Part IV (H1), `Adam` drove every rewired topology to 1.000 while `SGD` even favored rewired nulls over Real. The reason is transparent from our gradient-alignment proof: global backpropagation computes -∇_W_ ℒ directly across any arbitrary graph, rendering hardwired neuromodulatory routing redundant. Local three-factor plasticity lacks access to global error gradients and must instead rely on the fixed DAN→MBON projection matrix as an evolutionarily sculpted feedback-alignment pathway (Lillicrap et al., 2016). Once learning is constrained to local three-factor updates, the 21.58× opponent valence block immediately converts into high cosine alignment with the true behavioral gradient (cosθ = +0.27 to +0.68, sign agreement up to 94.1%), producing 100% vs. 0% separation on empirical PN recordings.

### Resolving the coarse-block vs. 15-compartment paradox

Had we stopped at Study 2, we might have attributed the biophysical advantage broadly to fine connectome wiring. Adding `Null-D` and `Null-D`_DM in Part III showed that a coarse 2-block structure ( `OR` = `21.58`× ) is already sufficient for single-timescale associative conditioning, real biological odor discrimination, continual retention, and homeostatic reversal—and can even avoid minor compartment-variance friction on homogeneous tasks. Part IV (H2) then revealed why evolution nevertheless built 15 segregated compartments rather than two monolithic valence blocks: FlyWire segregates fast-STM and slow-LTM channels within each valence block by more than five orders of magnitude (332,589× in PAM; 874,294× in PPL1). When neuromodulatory timescales are DAN-intrinsic (as observed biologically with nitric-oxide-expressing STM DANs vs. slow LTM DANs; Aso et al., 2019; Ichinose et al., 2015), scrambling fine compartments ( `Null-D`, `Null-D`_DM ) causes rapid counter-conditioning to contaminate slow LTM compartments ( `LTM` retention = `0.094` and `0.031` ), whereas intact FlyWire preserves both memories simultaneously ( `1.000` ).

### Direct recurrence vs. synaptic homeostasis and indirect feedback loops

Our H3 ablations establish a clean double dissociation inside the recurrent MB core. Direct MBON→DAN feedback—including prominent disinhibitory motifs such as GABAergic `MBON11 → PPL101` (293 synapses) and glutamatergic `MBON06 → PAM10/11` (399 synapses) and MBON05 → PAM07 (234 synapses)—is causally necessary and sufficient for broad second-order valence transfer ( `1.000` vs. `0.500` after `Real_no_MD` ). Conversely, direct MBON→DAN recurrence alone did not drive full reversal or CS-only extinction at λ = 0, nor did it propagate second-order transfer to the narrow 6-cell `assay_6cell` subset. Biologically, extinction and prediction-error-mediated reversal in *Drosophila* recruit both synaptic homeostatic recovery and multi-synaptic indirect feedback loops through SMP, CRE, and LH interneurons (Felsenberg et al., 2018; Eschbach et al., 2020) that lie outside the 4-class MB core modeled here. Extending this framework to include indirect SMP/CRE/LH feedback relays is a direct, testable next step.

### Methodological scope and limitations

Four scope limits should be kept explicit. First, all analyses examine one bilateral adult *Drosophila* connectome reconstruction (FlyWire FAFB v783) at a five-synapse threshold; paired seed tests quantify within-connectome task/initialization and null-bank variability rather than across-animal anatomical variance. Second, Part I was preregistered as a confirmatory benchmark ( `v1.2-prereg-amendment` ), whereas Parts II–IV are systematic mechanistic follow-ups constructed to explain and test the hypotheses arising from Part I. Third, our biophysical simulations use a single-compartment rate formulation rather than spiking multicompartmental biophysics, and `tx_23_68` is a transmitter-based valence proxy whose scale sensitivity contrasts with the normalization-invariant Rubin & Aso (2024) `assay_6cell` readout. Fourth, while real PN recordings ( Seki, Badel, Yang ) confirm ecological generalization in Parts III–IV, natural behavioral contexts also involve state-dependent modulation (hunger, novelty) and extra-MB convergence zones not yet modeled.

## 4. Methods

### 4.1 Connectome substrate and two-matrix separation

The substrate was extracted from the bilateral adult *Drosophila* FlyWire FAFB v783 `connections_princeton` release (Dorkenwald et al., 2024) by summing directed pre-to-post synapses and applying a five-synapse threshold (≥ 5). Retaining the four canonical MB classes yielded **6,235 neurons** (5,177 KCs, 685 ALPNs [285 with thresholded synapses onto KCs], 277 DANs [261 PAM, 16 PPL1], and 96 MBONs [23 GLUT, 51 ACh, 17 GABA, 5 unassigned]; 3,112 left and 3,123 right hemisphere) connected by **89,769 directed pairs** ( `mb_substrate_v783.npz, SHA-256 61d388d4c2ce29825b82b43fd6d7b9e3ca029e52242aec7241d87d2b19574f0a` ), including 22,298 PN→KC, 26,937 KC→MBON, 886 DAN→MBON (17,732 synapses), 481 MBON→DAN (6,372 synapses), and 638 MBON→MBON (23,911 synapses) arcs. Across all parts, the empirical sensory matrix S_r_ (PN→KC) was held fixed while downstream connectivity was manipulated.

### 4.2 Null and ablation graph families

Weighted/unweighted directed Maslov–Sneppen double-edge swaps (rejecting self-loops and parallel edges) generated all control families while certifying exact degree preservation: - **Null-A:** Global degree-preserving rewire across all blocks (Part I: 30 graphs, median 5.11% real-edge retention; Parts II–IV: 10 graphs, Valence OR 1.42–1.45× ). - **Null-B:** Transmitter-sign-stratified degree-preserving rewire ( `+1 ACh, -1 GABA/GLUT, 0 DA/other; Valence OR 1.77×` ). - **Null-C:** Role-preserving, compartment-scrambled rewire breaking DAN→MBON valence alignment (Valence OR 1.05–1.09× ). - **`Null-D` & `Null-D`_DM:** Coarse valence-block-preserving rewires performing swaps strictly within each `PAM/PPL1 × GLUT/AP/Other` sub-block ( `Null-D` : KC→MBON, DAN→MBON, and feedback rewired; `Null-D`_DM : DAN→MBON only). Both preserve the exact empirical Valence OR ( `21.5787×` ) while collapsing within-valence STM/LTM OR from `332,589× / 874,294×` down to 1.1–1.8× . - **Single-pathway ablations:** `Ablation-DM` (scrambles DAN→MBON only, Valence OR 0.92–1.44× ), `Ablation-KM` (scrambles KC→MBON only, Valence OR 21.58× ), `Ablation-FB` (scrambles MBON→DAN and MBON→MBON only), and exact zeroing controls Real_no_MD, Real_no_MM, and `Real_no_FB` (Part IV H3).

### 4.3 Part I: Supervised GraphSAGE-max benchmark

Details follow the frozen `v1.2-prereg-amendment` protocol (archive DOI 10.5281/zenodo.24984585 ). Each node received four binary role indicators plus x_k_(c) = ∑_p_ S_r,kp_ q_p_(c) / ∑_p_ S_r,kp_ on KCs. A 5 → 128 encoder fed two width-128 unweighted directed max-aggregation GraphSAGE layers (ReLU, separate root transforms) and a 128 → 1 sigmoid head (66,689 parameters), trained with Adam (lr 0.001, zero weight decay) on balanced 8-cue batches (40 active PNs: 16 shared, 16 class-private, 8 variable; disjoint train/eval/probe PCG64 streams).

The primary endpoint (TTC) was the first update ending a trailing-20 held-out mean ≥ 0.75 (cap 2,000; censored runs ranked 2,001). Crossed-layer interventions (RR, NR, RN, NN) ran for 768 updates across 16 seeds (10 MoLab + 6 Kaggle; 12 donors per seed), followed by frozen-weight donor swaps at update 768 and external PN geometry audits on Seki et al. (2017), Badel et al. (2016), Yang et al. (2023), and Chan et al. (2026).

### 4.4 Parts II–IV: Biophysical three-factor dopamine circuit, readouts, and protocols

#### Dynamics and normalization

Synapse matrices (W_km_, W_dm_, W_md_, W_mm_) were normalized per postsynaptic neuron either by a biological postsynaptic floor ( `bio_floor` : dividing each column by max(∑_i_ W_ij_, median_j’_ ∑_i_ W_ij’_), with reference scales km=1313.5, dm=121.0, md=15.0, mm=116.5–202.5 ) or by strict unit-L1 scaling ( `strict_unit` ). Plastic KC→MBON efficacies M_km_ were initialized to 1.0 and updated via local three-factor plasticity (Jiang & Litwin-Kumar, 2021, Eq. 4 in Part II; sync-free batched Euler integration in Parts III–IV) with efficacy bounds [0.05, 2.0] (or [0, 2] in Part II) and optional per-trial homeostatic drift M arrow (1 - λ)M + λ (Part III Exp 3B; Part IV H2).

#### Readouts

Three readouts were evaluated without refitting unless stated: (i) `tx_23_68` (mean activity of 68 ACh/GABA MBONs minus 23 GLUT MBONs, oriented so PAM LTD on GLUT increases approach), (ii) `assay_6cell` (behavior-anchored Rubin & Aso 2024 axis: `MBON33` minus MBON21/29 ), and (iii) `linear_96` (L2-regularized Ridge decoder fitted in `float64` on CPU across all 96 MBONs to avoid a CUDA MAGMA batched-solve bug in PyTorch 2.11.0+cu130 ). Compartment-specific STM ( `tx_STM` ) and LTM ( `tx_LTM` ) axes in Part IV H2 pooled canonical STM and LTM GLUT/AP subsets separately.

#### Empirical PN odor inputs

**( `study2B_bio_odors.npz`, `SHA-256 73546ae152f3195c…` ):** Published glomerular response matrices from Seki et al. (2017; 17 odors, 30 glomeruli, 146 PNs), Badel et al. (2016; 31 monomolecular odors, 37 glomeruli, 155 PNs), and Yang et al. (2023; 17 natural `megamat` odors, 29 glomeruli, 106 PNs) were rectified (≥ 0), perturbed with trial-to-trial Gaussian jitter (0.15σ on measured PNs), projected through column-normalized FlyWire S_r_, and sparsified via top-10% APL k-WTA competition.

#### Part IV specialized protocols

-*H1 (Backprop vs. 3-Factor & Alignment):* Exact cosine alignment cos(Δ W_3f_, -∇_W_ℒ) was evaluated over active existing synapses (W_km_ > 0, |∇_W_ℒ| > 10^-12^), and sign agreement over modified synapses (|Δ W_3f_| > 10^-12^). Global Backprop ( `Adam lr 0.05`, `SGD` lr 2.0) optimized M_km_ ∈ [0.05, 2.0] `via` softplus(-10(s_`+ -s_-))` on identical paired trials. - *H2 (Multi-Timescale STM/LTM):* Canonical STM and LTM partitions followed Aso & Rubin (2016) and Li et al. (2020). In H2-B, external US drove all PAMs or all PPL1s uniformly (= 1.0) while STM DANs modulated a fast trace (M_fast_, η=0.25, λ=0.10) and LTM DANs modulated a slow trace (M_slow_, η=0.03, λ=0.001), with total synaptic efficacy M = 0.5 M_fast_ + 0.5 M_slow_. - *H3 (Recurrent Second-Order Conditioning & Extinction):* MBON-to-DAN feedback used empirical neurotransmitter signs ( `+1 ACh, -1 GABA/GLUT`) driven by prediction shifts relative to naive baseline (δ r_m_ = r_m_ -r_m,base_), with rectified endogenous DAN activity d_eff_ = ReLU(I_US_ + g_fb_ δ r_m_ W_md_^signed^). Second-order accuracy on odor B was baseline-centered against pre-conditioning scores on B (exact ties scored 0.5) so g_fb_ = 0 provided an exact zero-shift control.

### 4.5 Statistical inference

Every topology comparison paired the real connectome against the within-seed median of each null/ablation family across N = 30 paired seeds (or odor pairs) using exact Wilcoxon signed-rank tests (one-sided as preregistered in Part I; two-sided in Parts II–IV) and reported paired median differences, rank-biserial correlation r, and exact win/loss counts.

## 5. Data, Code, and Provenance Availability

- **Complete Reproducible Archive (Parts I–IV, Zenodo CC-BY-4.0):**
- **Version 2.0 (Unified Parts I–IV):** https://doi.org/10.5281/zenodo.25240825 — contains both `SUBMISSION_PACKAGE.zip` (Part I `v1.2-prereg-amendment` derived confirmatory endpoints, null-graph manifests, and analysis scripts; Version 1.0 DOI `10.5281/zenodo.24984585` ) and `study2_2B_2C_biophysical_mechanisms.zip` (Parts II–IV verified connectome substrate `mb_substrate_v783.npz`, measured PN odor tables `study2B_bio_odors.npz`, all three self-contained Kaggle GPU notebooks, and all verified JSON/CSV results and audit reports).
- Concept DOI (all versions): https://doi.org/10.5281/zenodo.24984584.
- **Parts II–IV Biophysical & Mechanistic Execution Records (Kaggle GPU T4 x2 ):**
- Part II ( `Study 2` ): `notebook4e26481a17` v3 (11,262.9 s; `study2_results_summary.json`, `study2_partB_liu_grid.csv`)
- Part III ( `Study 2B` ): `notebook4d6db717a3` v1 (4,459.0 s; `study2B_specialist_results.json` ).
- Part IV ( Study 2C ): notebook9efeb8c43e v1 (387.8 s; study2C_unified_results.json ).
- **Verified Input Checksums (SHA-256):** `mb_substrate_v783.npz study2B_bio_odors.npz` ( `61d388d4c2ce29825b82b43fd6d7b9e3ca029e52242aec7241d87d2b19574f0a` ); `study2B_bio_odors.npz` (73546ae152f3195c883f824b96cf48da0123f1074c9f2a605f75515466bbbbfd ). All data and code underlying the findings are publicly available without restriction in the Zenodo archive above.

## Declarations

### Author contributions

S.V. conceived the study, designed and executed all computational benchmarks and simulations, and drafted the manuscript; L.T. and S.S. contributed to conceptual framing, analytical interpretation, and critical revision of the manuscript. All authors read and approved the final manuscript.

### Use of AI-assisted tools

AI-assisted tools were used solely for language editing and software implementation support; all experimental designs, analyses, numerical audits, and scientific interpretations were carried out and verified by the authors.

## Supplementary Material

**Supplementary Figure S1.**
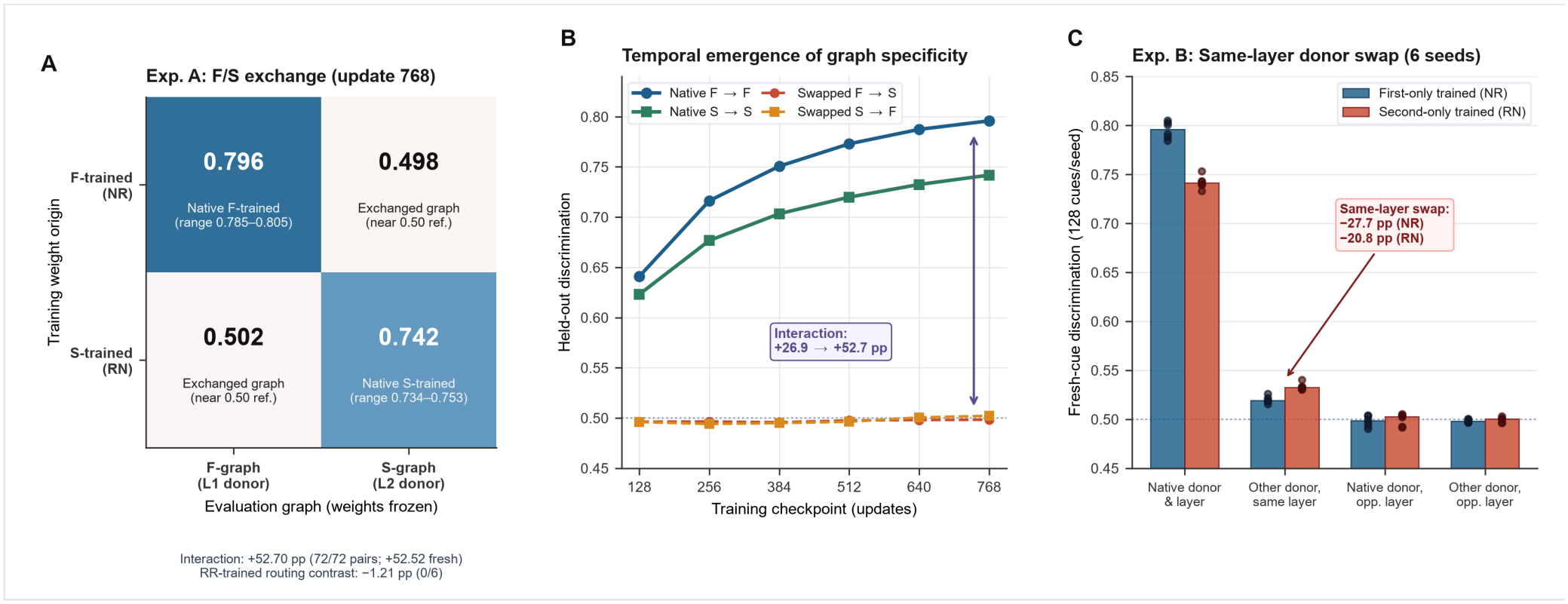
Part I frozen-weight graph-identity audit (six archived Kaggle seeds, update 768). Exchanging layer donor adjacencies collapses discrimination from 0.796/0.742 to 0.498/0.502 (paired interaction +52.70 pp; +52.52 pp on 128 fresh cues), and swapping donors at the same layer reduces fresh-cue discrimination by 27.66 and 20.83 pp.

**Supplementary Figure S2.**
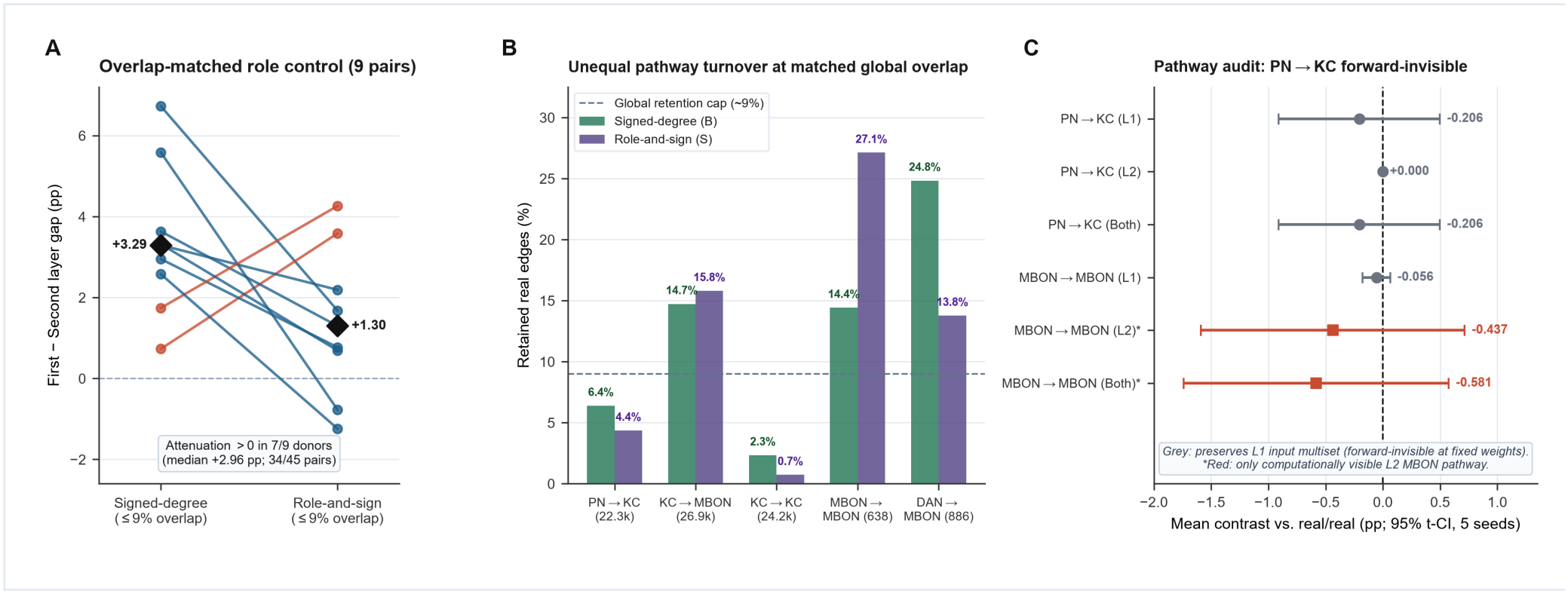
Part I overlap-matched role-constrained rewiring controls (9 donors, ≤ 9% global retention), pathway-turnover confound diagnostics, and forward invisibility of PN→KC partner identity under shared role features in GraphSAGE-max.

**Supplementary Figure S3.**
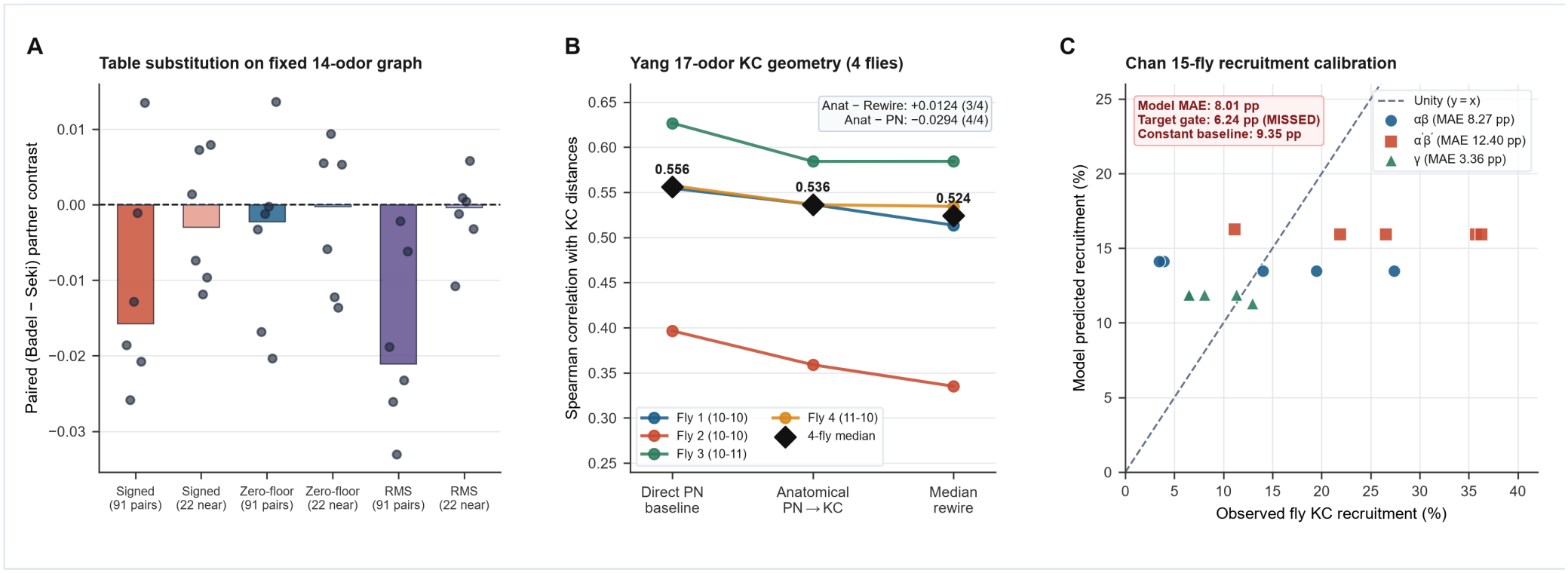
Part I external sensory validation panels: shared 14-odor Badel-minus-Seki response-table substitution, Yang 2023 17-odor 4-fly Spearman prediction comparison, and Chan 2026 15-fly leave-one-fly-out recruitment calibration (8.01 vs. 6.24 pp MAE tolerance).

**Supplementary Figure S4.**
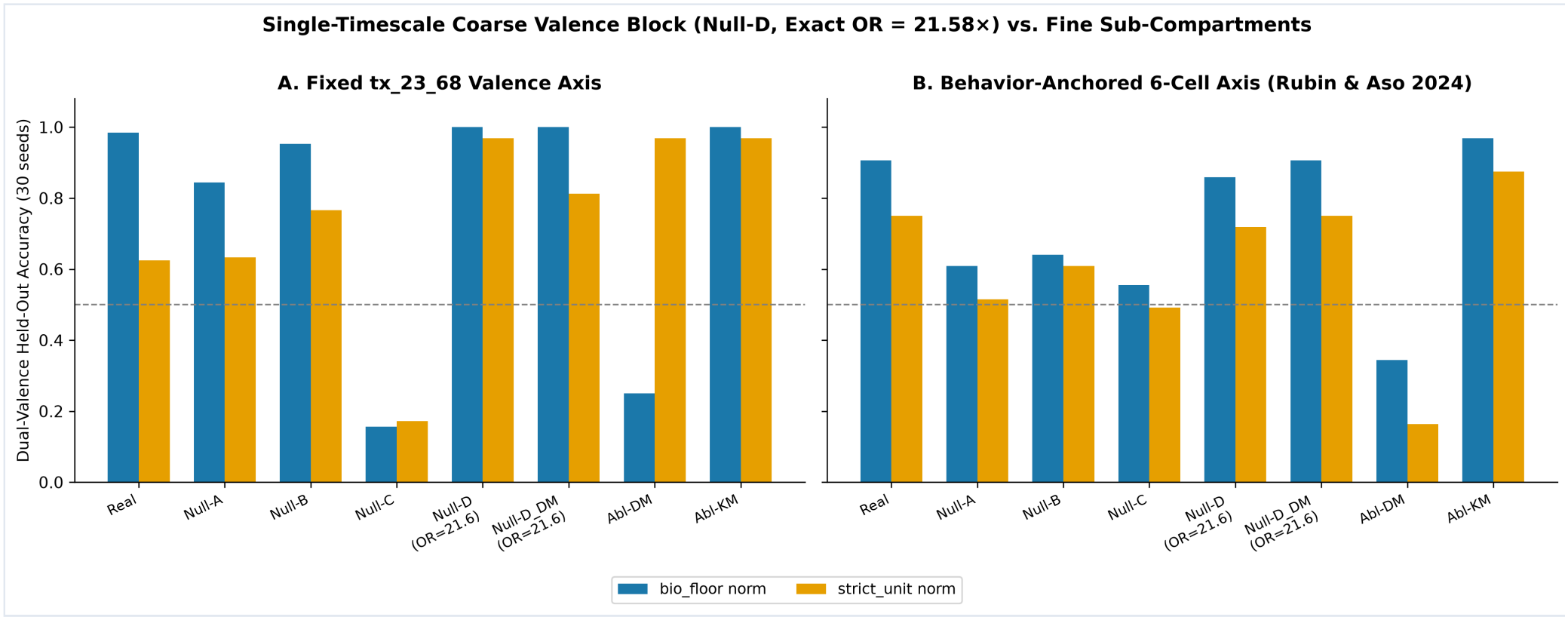
Part III (Study 2B, Exp 1): Single-timescale Dual-Valence conditioning across 30 paired seeds comparing Real FlyWire against `Null-D` and `Null-D`_DM (both holding the exact 21.58× coarse valence block invariant while scrambling fine sub-compartments). On single-timescale tasks, `Null-D` and `Null-D`_DM fully match or slightly exceed Real On `tx_23_68` ( `1.000 vs. 0.984` ) and match Real on `assay_6cell` ( `0.859 / 0.906 vs. 0.906` ), establishing the baseline against which Part IV’s multi-timescale separation ( Figure 10B ) is measured.

## References

Aso Y, Ray RP, Long X, Bushey D, Cichewicz K, Ngo T-T, Sharp B, Christoforou C, Hu A, Lemire AL, Tillberg P, Hirsh J, Litwin-Kumar A, Rubin GM. Nitric oxide acts as a cotransmitter in a subset of dopaminergic neurons to diversify memory dynamics. eLife. 2019;8:e49257. 10.7554/eLife.49257

Aso Y, Rubin GM. Dopaminergic neurons write and update memories with cell-type-specific rules. eLife. 2016;5:e16135. 10.7554/eLife.16135

Badel L, Ohta K, Tsuchimoto Y, Kazama H. Decoding of context-dependent olfactory behavior in *Drosophila*. Neuron. 2016;91(1):155–167. 10.1016/j.neuron.2016.05.022

Barth J, Dipt S, Pech U, Hermann M, Riemensperger T, Fiala A. Differential associative training enhances olfactory acuity in *Drosophila melanogaster*. Journal of Neuroscience. 2014;34(5):1819–1837. 10.1523/JNEUROSCI.2598-13.2014

Campbell RAA, Honegger KS, Qin H, Li W, Demir E, Turner GC. Imaging a population code for odor identity in the *Drosophila* mushroom body. Journal of Neuroscience. 2013;33(25):10568–10581. 10.1523/JNEUROSCI.0682-12.2013

Chan ICW, Kalle Kossio FY, Tavosanis G. Biased connectivity shapes food odor categorization in the *Drosophila* mushroom body. Cell Reports. 2026;45(10):117911. 10.1016/j.celrep.2026.117911

Dorkenwald S, Matsliah A, Sterling AR, et al. Neuronal wiring diagram of an adult brain. Nature. 2024;634:124–138. 10.1038/s41586-024-07558-y

Eichler K, Li F, Litwin-Kumar A, et al. The complete connectome of a learning and memory centre in an insect brain. Nature. 2017;548:175–182. 10.1038/nature23455

Eschbach C, Fushiki A, Winding M, Schneider-Mizell CM, Shao M, Arruda R, Eichler K, Valdes-Aleman J, Ohyama T, Thum AS, Gerber B, Fetter RD, Truman JW, Litwin-Kumar A, Cardona A, Zlatic M. Recurrent architecture for adaptive regulation of learning in the insect brain. Nature Neuroscience. 2020;23(4):544–555. 10.1038/s41593-020-0607-9

Felsenberg J, Jacob PF, Walker T, Barnstedt O, Edmondson-Stait AJ, Pleijzier MW, Otto N, Schlegel P, Sharifi N, Perisse E, Smith CS, Lauritzen JS, Costa M, Jefferis GSXE, Bock DD, Waddell S. Integration of parallel opposing memories underlies memory extinction. Cell. 2018;175(3):709–722.e15. 10.1016/j.cell.2018.08.021

Hamilton WL, Ying R, Leskovec J. Inductive representation learning on large graphs. Advances in Neural Information Processing Systems (NeurIPS). 2017;30:1024–1034.

Hige T, Aso Y, Modi MN, Rubin GM, Turner GC. Heterosynaptic plasticity underlies aversive olfactory learning in *Drosophila*. Neuron. 2015;88(5):985–998. 10.1016/j.neuron.2015.11.003

Honegger KS, Campbell RAA, Turner GC. Cellular-resolution population imaging reveals robust sparse coding in the *Drosophila* mushroom body. Journal of Neuroscience. 2011;31(33):11772–11785. 10.1523/JNEUROSCI.1099-11.2011

Ichinose T, Aso Y, Yamagata N, Abe A, Rubin GM, Tanimoto H. Reward signal in a recurrent circuit drives appetitive long-term memory formation. eLife. 2015;4:e10719. 10.7554/eLife.10719

Jiang L, Litwin-Kumar A. Models of heterogeneous dopamine signaling in an insect learning and memory center. PLOS Computational Biology. 2021;17(8):e1009205. 10.1371/journal.pcbi.1009205

Li F, Lindsey JW, Marin EC, et al. The connectome of the adult *Drosophila* mushroom body provides insights into function. eLife. 2020;9:e62576. 10.7554/eLife.62576

Lillicrap TP, Cownden D, Tweed DB, Akerman CJ. Random synaptic feedback weights support error backpropagation for deeplearning.Nature Communications. 2016;7:13276. 10.1038/ncomms13276

Liu Y. When does the real wiring win? Testing connectome structure–function claims against unmeasured physiology. arXiv preprint. 2026;arXiv:2611.14508. https://arxiv.org/abs/2611.14508

Owen AB. The pigeonhole bootstrap. Annals of Applied Statistics. 2007;1(2):386–411. 10.1214/07-AOAS122

Rubin GM, Aso Y. New genetic tools for mushroom body output neurons in *Drosophila*. eLife. 2024;12:RP90523. 10.7554/eLife.90523

Seki Y, Dweck HKM, Rybak J, Wicher D, Sachse S, Hansson BS. Olfactory coding from the periphery to higher brain centers in the *Drosophila* brain. BMC Biology. 2017;15:56. 10.1186/s12915-017-0389-z

Yang J-Y, O’Connell TF, Hsu W-MM, Bauer MS, Dylla KV, Sharpee TO, Hong EJ. Restructuring of olfactory representations in the fly brain around odor relationships in natural sources. bioRxiv preprint. 2023. 10.1101/2023.02.15.528627

Zheng Z, Li F, Fisher C, et al. Structured sampling of olfactory input by the fly mushroom body. Current Biology. 2022;32(15):3334–3349.e6. 10.1016/j.cub.2022.06.031

